# The *Krt16* R123C hotspot mutation drives pachyonychia congenita-like palmoplantar keratoderma in mice

**DOI:** 10.64898/2026.12.04.771443

**Authors:** Amanda C. Orosco, Sonal Ghodke, Erez Cohen, Beau Su, Craig Johnson, Janice Schwartz, Pierre A. Coulombe

**Affiliations:** Department of Cell & Developmental Biology, University of Michigan Medical School, Ann Arbor, MI; Cellular and Molecular Biology Graduate Program, University of Michigan Medical School, Ann Arbor, MI; Pachyonychia Congenita Project, Salt Lake City, Utah, USA; Department of Dermatology, University of Michigan Medical School, Ann Arbor, MI; Rogel Cancer Center, University of Michigan, Ann Arbor, MI

**Keywords:** skin, keratinocytes, keratin, intermediate filaments, knock-in mouse model, palmoplantar epidermal differentiation disorder, genodermatosis, differentiation, innate immunity

## Abstract

Pachyonychia congenita (PC) is a rare skin disorder with painful and debilitating palmoplantar keratoderma (PPK) as its most significant symptom. PC is caused by missense alleles in one of five stress-responsive keratin genes, *KRT6A-C*, *KRT16* and *KRT17*. While *Krt16* homozygous null mice recapitulate PC-like pathology, complete loss of K16 does not fully model the effects of missense alleles in disease progression or preclinical testing. Here, we used CRISPR-Cas9 to introduce an R123C allele at the mouse *Krt16* locus, corresponding to human K16 R127C, the most frequent pathogenic *KRT16* variant in PC. *Krt16^R123C*/R123C*^* mice developed lesions in footpad skin and oral mucosa by 5.5 months of age. Histologically, the footpad skin lesions displayed acanthosis and hyperkeratosis without evidence of cell fragility, mimicking PC-related PPK. Transcriptomic analysis identified 531 differentially expressed genes in lesional footpad skin relative to control, together reflecting a significant dysregulation of AP2α and epidermal differentiation, and of NF-kB and inflammation. Follow-up analyses confirmed these findings and uncovered dysregulation of type I interferon signaling in *Krt16^R123C*/R123C*^* mice. Cell culture assays showed that, relative to wildtype mouse K16, expression of K16 R123C markedly disrupted filament organization in A431 tumor keratinocytes and failed to rescue the differentiation defects occurring in *KRT16* null human NTERT keratinocytes. Collectively, our findings in *Krt16^R123C/R123C^* mice point to defects in epidermal differentiation as the initial driver of PPK lesions in PC, with dysregulated inflammation and innate immunity subsequently amplifying disease progression, while establishing a long-awaited model amenable to testing allele-specific therapies *in vivo*.

**SIGNIFICANCE:** Pachyonychia congenita (PC) is a rare disorder typified by life-altering, painful calluses arising in palm and sole skin, beginning a year after birth. This disorder is caused by dominantly-acting missense variants in any one of five keratin genes, *KRT6A-C*, *KRT16* and *KRT17,* which are expressed at sites of PC lesions and are stress-inducible in their regulation. There is no effective treatment for PC, owing in part to the lack of suitable mouse models. Here, we report that a newly created mouse strain carrying a PC-causing variant in the *Krt16* gene develops calluses in footpad skin that closely mimic PC. This mouse strain offers an unprecedented model for the study of PC and development of therapies for this disorder.

## INTRODUCTION

Pachyonychia congenita (PC) is a rare condition (an estimated 10K cases worldwide) defined by anomalies in ectoderm-derived tissues, including nail dystrophy, oral leukokeratosis, sebaceous cysts, and natal teeth, along with palmoplantar keratoderma (PPK), its most debilitating manifestation (1–4). PPK is a highly penetrant feature of PC and manifests as severe, focal thickening of the skin of the palms and soles at sites experiencing pressure stress (2–4). Histologically, there is pronounced thickening of the living (acanthosis) and stratum corneum (hyperkeratosis) layers in palmoplantar epidermis (2, 3, 5). PC does not shorten lifespan but profoundly diminishes quality of life as affected individuals experience, on a daily basis, severe plantar pain from PPK lesions, making everyday tasks difficult (2, 6–8). Most cases of PC result from dominantly-acting pathogenic variants affecting the coding sequence of any one of five keratin genes, *KRT6A*, *KRT6B*, *KRT6C*, *KRT16* or *KRT17* (2, 5, 9–11). The *KRT6A-C* paralogs encode type II keratin proteins, while *KRT16* and *KRT17* code for type I keratin proteins (12). Per the revised nomenclature recently devised for rare genetic skin diseases, PC is designated as pEDD-“X”-PC, where pEDD stands for palmoplantar epidermal differentiation disorder and “X” identifies the gene that carries the PC-causing pathogenic genetic variant (e.g., pEDD-*KRT16*-PC) (13). There is no effective treatment for PC (2, 14–18) though off-label studies using erlotinib, in particular, yielded promising findings (19–22).

Modeling pEDD-PCs, in either mouse or cell culture models, has been very challenging (4, 23). Mice homozygous null for *Krt16* (*Krt16^null/null^*) develop PC-like PPK lesions by two months of age (24) that are morphologically and molecularly similar to PC (22, 23, 25, 26).

However, while born in the expected Mendelian ratio, two-thirds of *Krt16^null/null^* die by the time of weaning (∼3 weeks post-birth), likely because of severe oral lesions manifesting early (24). The latter reality, along with the rarity of PC cases that result from the equivalent of null alleles in *KRT16* (1), significantly limit their usefulness. Mice homozygous null for *Krt17* spontaneously develop an intriguing hair phenotype (27) but do not develop oral or PPK-like lesions (27). Mice double-null for *Krt6a* and *Krt6b,* which lie adjacent in the human and mouse genomes (see (28) and refs. therein) develop massive oral lesions that precipitate their death within a week after birth, limiting their usefulness as a preclinical model (29). In stark contrast, mice homozygous null for *Krt6a*, the dominant *Krt6* paralog in skin (28), do not show a phenotype at baseline (30). Finally, mice expressing a mutant *Krt75* allele (N158del) develop hair and nail defects that reportedly resemble PC (31); however, the orthologous gene in the human, *KRT75*, has yet to be implicated in this disorder (see www.pachyonychia.org). Thus, there is a pressing need for skin tissue-level models that are genotypically and phenotypically relevant to PC and are suitable for testing therapies, including allele-specific strategies (32).

Here, we report the creation and characterization of a novel germline knock-in mouse line, *Krt16* R123C, which is orthologous to *Krt16 R127C* in the human. The *KRT16* R127C allele was chosen because it accounts for >25% of all *KRT16* variants listed in the International PC Research Registry (out of 489 cases involving *KRT16*; (1)). The resulting *Krt16^R123C*/R123C*^* mice spontaneously develop PPK-like lesions that recapitulate PC-associated PPK at the morphological and molecular levels. Complementary cell-based assays showed that expression of the K16 R123C mutant protein disrupts keratin filament network architecture in transfected A431 keratinocytes and fails to rescue the stratification and differentiation defects exhibited by *KRT16* null human NTERT keratinocytes. Analysis of the *Krt16^R123C*/R123C*^* mouse model and of human NTERT keratinocytes strongly suggest that keratinocyte differentiation defects represent the initiating event in PC-associated PPK, and that this is followed by a markedly amplified and dysregulated stress response that account for the complex, painful and chronic character of these lesions in palmoplantar skin. While *Krt16^R123C*/R123C*^* mice carry a few limitations as a model for PC, they involve the second most frequent PC-causing allele in the human (1) and are amenable to the testing of allele-specific therapies specifically designed for PC.

## RESULTS

### The Krt16 locus presents challenges for targeted genome editing

CRISPR-Cas9 genome editing was used to knock-in a R123C allele in the *Krt16* locus (33). Initial attempts made use of a single guide RNA but were unsuccessful as they resulted in founders carrying varying indel alleles occurring proximal to codon 123 in *Krt16*. We repeated the experiment using two guide RNAs ((34); see Methods) targeting PAM sites 5’ and 3’ proximal to codon 123 (**Suppl. Fig. 1A**). Potential founders were screened by sequencing a PCR product encompassing codon 123 and the guide RNA sites. Like the previous CRISPR editing attempt, most founders showed indels at or near codon 123, but three founders showed the editing event resulting in R123C in *Krt16*. These three founders were backcrossed to wild type (WT) C57Bl/6 mice for >6 generations to eliminate off-target effects. Subsequent analyses using whole genome sequencing revealed that the genome of one of these lines has a 2-bp deletion at codon 100 in *Krt16* resulting in a nonsense codon at position 105. A second line features an ∼15 kb deletion beginning 95 nucleotides into intron 1 of the *Krt16* gene (these sites were not covered by the initial PCR screen). The third line showed an intact open reading frame at the *Krt16* locus but had, in addition to R123C, two additional single nucleotide substitutions affecting the coding sequence, resulting in C4R and L109P variants (**Suppl. Fig 1B**). This line, *Krt16* C4R L109P R123C, was designated *Krt16* R123C* and retained for further analysis.

### Additional gene variants are a relatively frequent occurrence in individuals with PC

We reviewed multi-gene panel reports (49 or 50 genes/case) from a subset of patients enrolled in the International PC Research Registry to determine if two or more variants occur in the same PC gene, a different PC gene, or a different gene implicated in PPK or other genetic skin disorders (see Methods). Of the unique 272 patients included in this analysis, 59 (21.7%) have a pathogenic or likely pathogenic (P/LP) variant and 5 (1.8%) have a variant of uncertain significance (VUS) in the *KRT16* gene (**Suppl. Table 1**). Of 59 patients with a P/LP variant in *KRT16*, 27 (45.8%) carried R127C, already known to be the most frequent *KRT16* variant. Next, we sought to determine whether the additional off-target mutations observed in the R123C* mouse are represented. Codons C4 and L109 in mouse *Krt16* correspond to *KRT16* C4 and L113 in human *KRT16*. In both human and mouse, codon R127 lies at the start of the α-helical rod domain (coil 1A), whereas C4 and L113 map to the non-helical, N-terminal head domain.

The human equivalents of the two additional changes, C4R and L113P, were not observed in any of the PC registry patients tested and are not reported in ClinVar (35). Likewise, C4R is completely absent and L113P was observed once in 1,614,162 alleles in gnomAD v4 (36).

Besides, our analysis showed that no patient with a PC-causing mutation in this group harbors another variant in the same PC gene (**Suppl. Table 2**). Interestingly, however, our analysis revealed that among 140 patients with a P/LP variant in either *KRT6A-C*, *KRT16*, or *KRT17*, 61 (43.6%) also carried a variant in another gene included in the multi-gene panel, with 10 of them called as a P/LP (*GJB2*, n = 6; *WNT10A*, n = 4), and the remaining 51 called as VUS (**Suppl. Table 3**). These findings clearly indicate that multi-variant genotypes are common in PC since nearly one-third with a P/LP variant in a PC-causing keratin gene (n=272) harbor variants in additional genes causing PPK or a related genetic skin disorder. Accordingly, the *Krt16* R123C* strain reflects, rather than departs from, the genetic complexity that typifies PC (note: additional analyses, at the protein level, are related below).

### Krt16 R123C* homozygous mice are viable and develop skin and oral lesions as adults

Throughout serial backcrossing, *Krt16^WT/R123C*^* (heterozygous) mice appeared entirely normal (data not shown). After 6 generational backcrosses of heterozygous *Krt16^WT/R123C*^* to WT C57Bl/6 mice, we conducted intercrosses between *Krt16^WT/R123C*^* males and females, selected the *Krt16^R123C*/R123C*^* homozygotes and monitored them relative to WT controls and *Krt16^R123C*/WT^* heterozygotes over time. *Krt16^R123C*/R123C*^* mice are born in a normal mendelian ratio and are viable until at least 15 months of age (n>48 mice analyzed). Early on after birth, *Krt16^R123C*/R123C*^* mice gain weight normally but, starting at P14 through P30, they are smaller and exhibit a lower body weight than age-matched WT mice (**Fig. 1A**). Beginning at 5.5 months of age, *Krt16^R123C*/R123C*^* mice develop pigmented calluses that are PPK-like in the epidermis of the ventral moiety of their front paws (**Fig. 1B**). These lesions are highly similar in appearance to those arising spontaneously in 2-months old *Krt16^null/null^* mice (24). The hind paw footpad skin of *Krt16^R123C*/R123C*^* mice does not exhibit PPK or significant thickening compared to WT controls (**Suppl. Fig. 2A and 2B**). The lesions arising in *Krt16^R123C*/R123C*^* forepaw skin are fully penetrant, grow modestly in severity over time after 5.5 months of age and do not resolve (**Suppl. Fig. 2C).** Histologically, front paw lesions in 6 months old *Krt16^R123C*/R123C*^* mice show significant acanthosis and hyperkeratosis in the epidermis of paw pads, and mild inflammatory infiltrate in the underlying dermis (**Fig. 1C**; see quantitation in **Fig. 1D**). There is no obvious sign of cell lysis at this level of resolution (**Fig. 1C**). Skin histology in other body sites appear normal in adult *Krt16^R123C*/R123C*^* mice (see histology of back and tail skin, with quantitation of epithelial thickness, in **Suppl. Fig. 2 A-D**). The dorsal tongue epithelium, however, shows significant thickening (**Fig. 1E**; quantitation reported in **Fig. 1F**) though, here again, there is no evidence of cell lysis. Additionally, filiform papillae in the dorsal tongue epithelium of *Krt16^R123C*/R123C*^* mice show altered architecture (inset of **Fig. 1E**). Such oral lesions, which are a recurrent finding in PC (2, 3, 14), may play a role in the smaller size of *Krt16^R123C*/R123C*^* mice, as was previously shown to be the case in *Krt16^null/null^* mice (24) and especially in *Krt6a/Krt6b* double-null mice (29).

**Figure 1.**
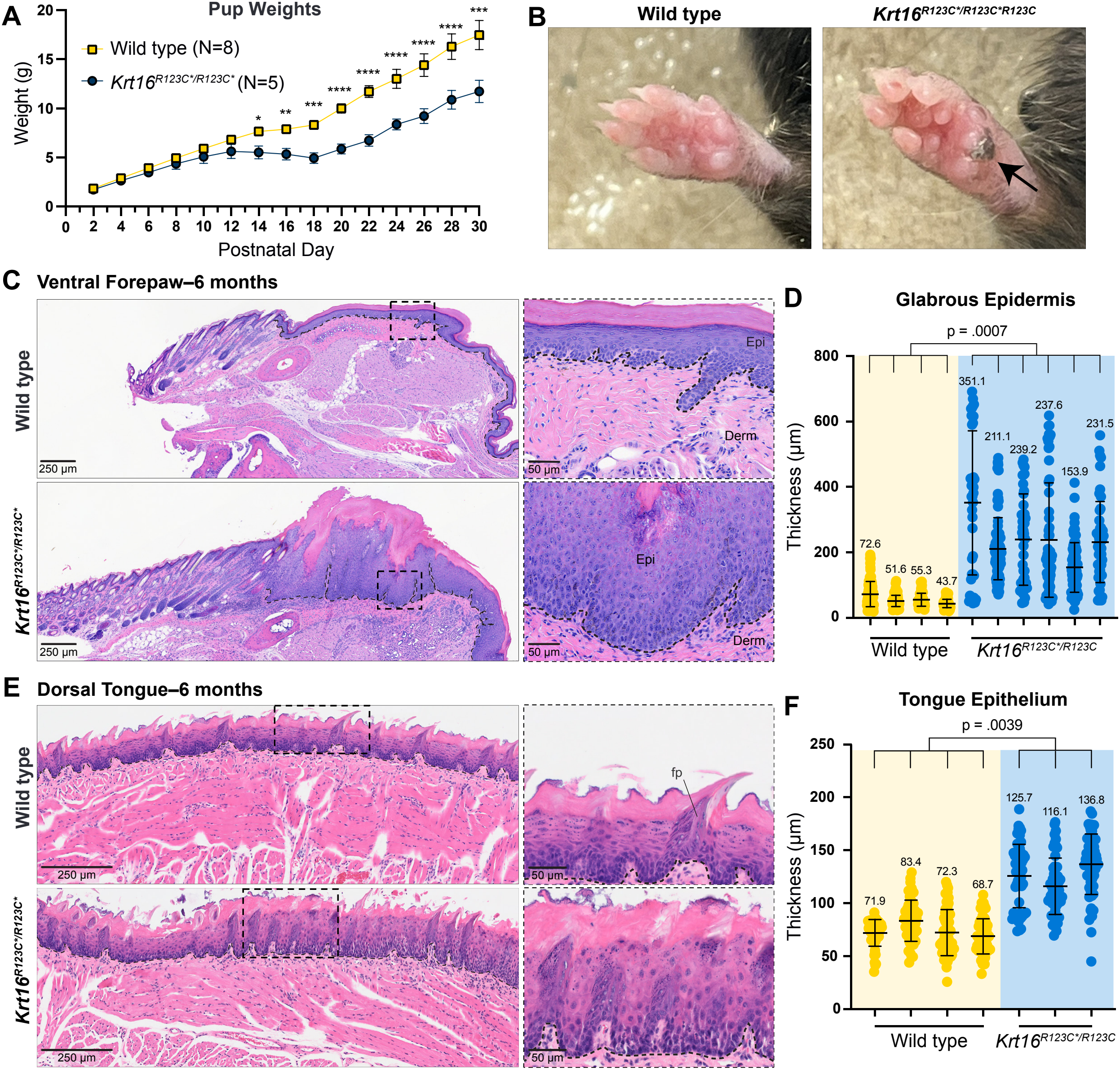
***Krt16^R123C*/R123C*^* mice experience thickened, palmoplantar keratoderma-like forepaw lesions and thickening of tongue epithelium.** (A) Pup weights between P2 to P30, measured every other day. Two-way ANOVA with Sidak’s multiple-comparisons test. P values are reported in figures (* P<0.05, ** P<0.01, *** P<0.005, **** P<0.0001. (B) Gross images of forepaws with arrowhead pointing to PPK-like lesion. (C) H&E-stained forepaw sections show hyperkeratosis in ventral glabrous skin of *Krt16^R123C*/R123C*^* mice. Insets display the increased thickness of the epidermis and lack of cell lysis or fragility.

**Figure 2.**
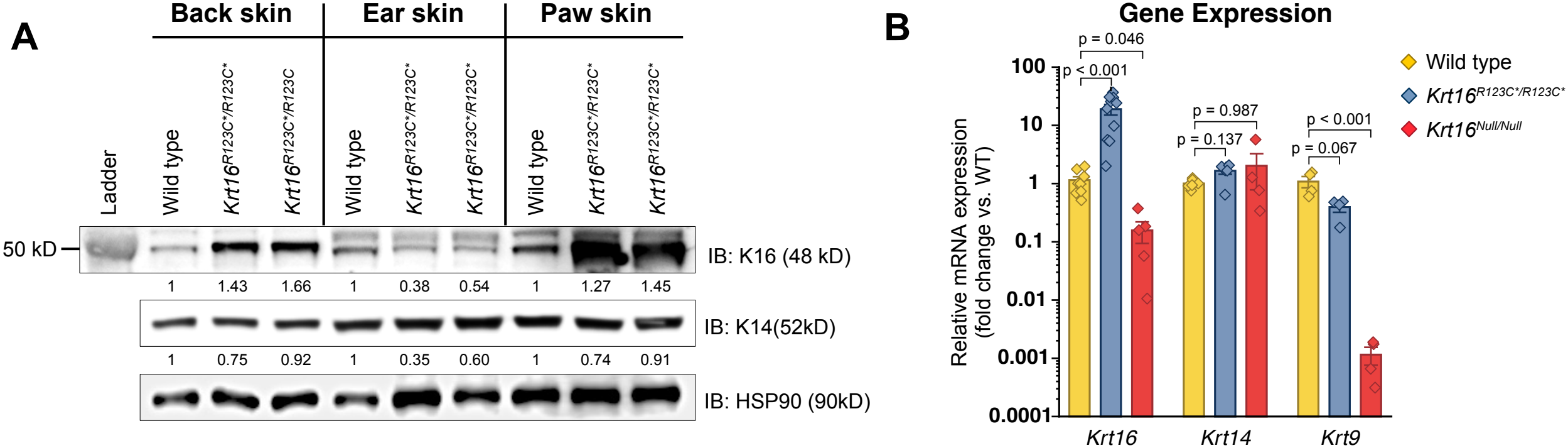
K16/*Krt16* upregulated in back and paw skin of *Krt16^R123C*/R123C*^* mice. (A) Western blot of whole tissue lysates from back, ear, and paw skin of wild type (WT) and *Krt16^R123C*/R123C*^* mice (WT n=1, *Krt16^R123C*/R123C*^* n=2). The numbers below each lane indicate the mean fold change in K16 or K14 band intensity normalized to HSP90 and expressed relative to wild type, averaged across two technical replicate immunoblots. (B) *Krt16*, *Krt14*, and *Krt9* mRNA expression by qRT-PCR in WT and *Krt16^R123C*/R123C*^* mice. Symbols indicate a fold change from an individual mouse compared to WT. Data represented as mean±SEM of fold change. N > 3. One-way ANOVA followed by Dunnett’s multiple-comparisons test against WT; adjusted p values shown.

### K16 is induced at the transcript and protein levels in Krt16^R123C*/R123C*^ mouse skin

We used western blotting of total urea-soluble proteins to show that, at 6 months of age, the steady state levels of K16 are elevated in paw skin and back skin of *Krt16^R123C*/R123C*^* mice relative to WT controls, and less so in ear skin (**Fig. 2A**). By contrast the steady state levels of K14 were similar in paw, back and ear skin of *Krt16^R123C*/R123C*^* mice (**Fig. 2A**). Parallel RT-qPCR analyses of total RNA extracted from 6 months old mice showed elevated levels of *Krt16* mRNA in lesional ventral paw skin of *Krt16^R123C*/R123C*^* mice and, as expected, are barely detectable in 2-months old *Krt16^null/null^* mice, relative to WT controls (**Fig. 2B**). These findings show that, as is the case in PPK lesions of individuals with PC (25, 37, 38), *Krt16* and K16 are expressed at supra-physiological levels in the skin of *Krt16^R123C*/R123C*^* mice relative to WT controls. The RNA findings were confirmed and extended through bulk RNA sequencing analysis, reported next.

### Bulk RNAseq analysis of lesional Krt16^R123C*/R123C*^ mouse footpad skin

Previous transcriptomic analyses of PPK lesional skin from PC patients (37) and *Krt16^null/null^* mouse paw skin (25) revealed a profound dysregulation of differentiation- and immune-related genes in both settings. To determine how closely the *Krt16^R123C*/R123C*^* mice recapitulate these molecular findings, we isolated total RNA from 6-month old homozygous mutant and WT forepaws for bulk RNA-sequencing (n=3 males, n=3 females in each group). The resulting data was subjected to hierarchical clustering of differentially expressed genes (DEGs; log2FC ≥ 1, padj ≤ 0.05), comparing mutant and WT samples (**Fig 3A**). Biological replicates clustered tightly together, indicating low sample-to-sample variation, with a clear distinction between mutant and WT mice but no distinction between sexes (**Suppl. Fig. 4A**). There were 531 DEGs in total, with 452 upregulated and 79 downregulated, in *Krt16^R123C*/R123C*^* relative to WT (**Fig. 3B**). Chitinase-like (*Chil3*, log_2_FC = 8.2 fold; *Chil4*, 9.5 fold), small proline rich protein (*Sprr2f*, 7.5 fold; *Sprr2i*, 7.0 fold), and interleukins (*Il24*, 7.8 fold; *Il19*, 7.4 fold) were among the most upregulated genes in front paw skin of *Krt16^R123C*/R123C*^* mice, suggesting that differentiation and immune-related processes are activated in the PPK-like lesions. Further, the marked asymmetry between up- and downregulated genes suggests that the transcriptional response to the *Krt16^R123C*/R123C*^* mutation favors gene activation rather than repression.

**Figure 3.**
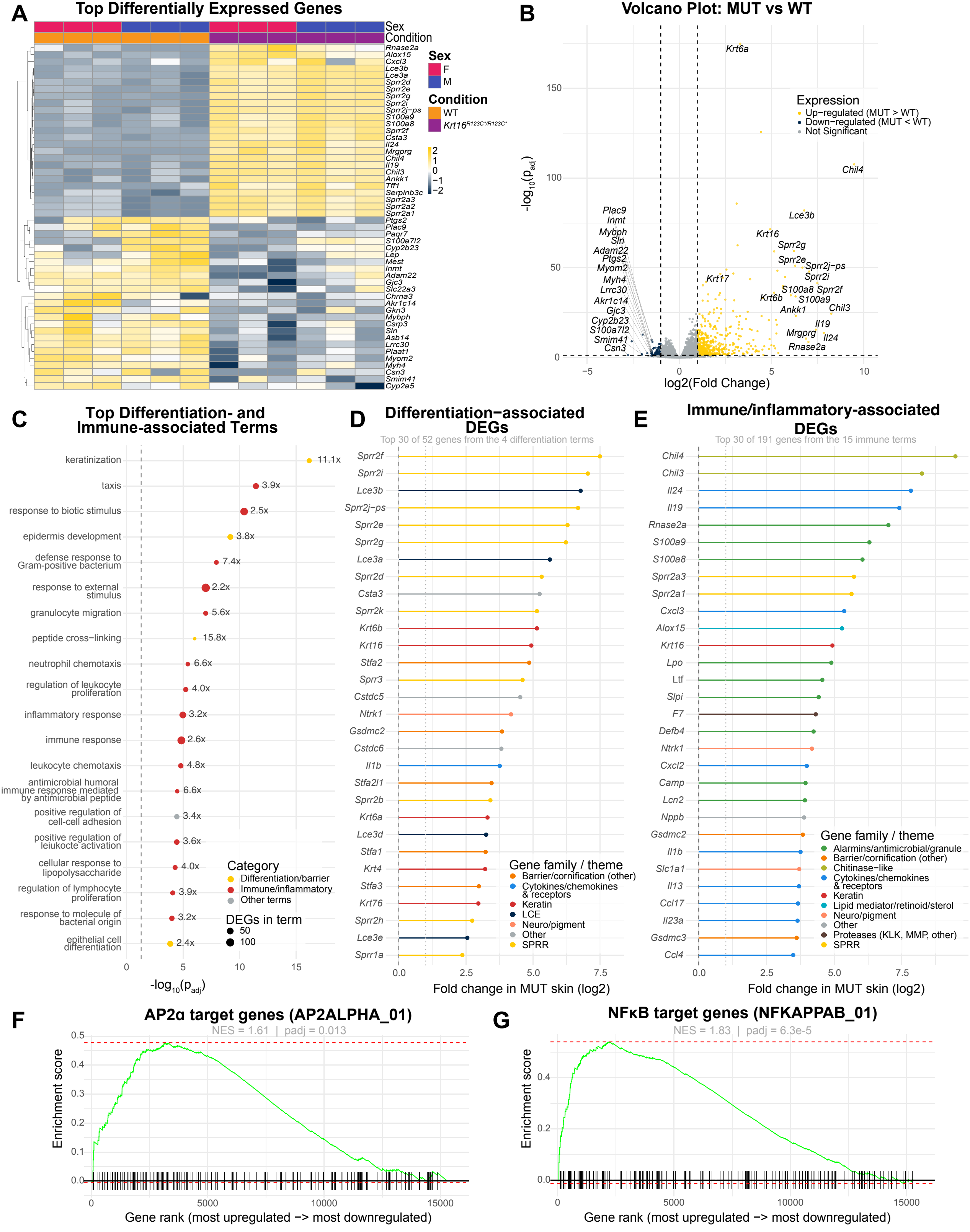
The R123C* allele leads to dysregulation of differentiation and enhanced inflammatory transcriptional processes in lesional paw epidermis. (A) Heatmap of top 50 differentially expressed genes (adjusted p < 0.05, |log2 fold change| > 1) in glabrous epidermis when comparing *Krt16^R123C*/R123C*^* versus wildtype (WT) mice showing each gene’s row z-score of log2(DESeq2-normalized counts + 1). Columns are individual biological replicates, with n=6 per genotype. (B) Volcano plot of differentially expressed genes. (C) Overrepresentation analysis of the 452 upregulated genes within Gene Ontology biological processes. (D, E) Log2 fold change of the 30 most changed genes from the four epidermal differentiation terms (D) and 30 from the 15 immune/inflammatory terms (E) shown in C. (F, G) Gene set enrichment plots for AP2ɑ (F) and NF-κb (G) in which target genes are shifted toward higher expression for both in *Krt16^R123C*/R123C*^* skin. WT = wild type, MUT = *Krt16^R123C*/R123C*^*.

Next, we conducted pathway enrichment analysis using Gene Ontology Biological Process (GO-BP) knowledgebase (39, 40) to determine which processes were altered in mutant versus WT paw skin. Downregulated genes (n=79) produced no significant terms. Analysis of the 452 upregulated genes revealed a significant enrichment for differentiation- and immune-related pathways (**Fig. 3C**; for full list of significant terms, see **Suppl. Data File 1**). “Keratinization” (GO:0031424; adjusted p = 6.8 x 10^-17^; 11.1-fold enrichment) was one of the most statistically enriched terms (26 out of 78 genes; 33.3%). Additional terms clearly related to the epidermis and its differentiation were also enriched, including “epidermis development” (GO:0008544; adjusted p = 6.6 x 10^-10^; 3.8-fold), “peptide cross-linking” (GO:0018149; adjusted p = 9.2 x 10^-7^; 15.8-fold), and “epithelial cell differentiation” (GO:0030855; adjusted p = 1.3 x 10^-4^; 2.4-fold). Otherwise, immune and inflammatory processes were also enriched in mutant skin, led by “response to biotic stimulus” (GO:0009607; adjusted p = 3.9 x 10^-11^; 2.5-fold), which captured 109 of 1,423 annotated genes (7.7%). Additional terms supporting this signature included “response to external stimulus” (GO:0009605; adjusted p = 9.8 x 10^-8^; 2.2-fold), “neutrophil chemotaxis” (GO: 0030593; adjusted p = 3.7 x 10^-6^; 6.6-fold), and “inflammatory response” (GO: 0006954; adjusted p = 1.0 x 10^-5^; 3.2-fold) (see **Fig. 3C**). Together, such findings convey a broad activation of innate immune and inflammatory signaling in

*Krt16^R123C*/R123C*^* lesional paw skin relative to WT controls.

We next ranked genes related to differentiation and immune terms, separately, by log_2_ fold change. The 30 genes showing the largest increases for each category are listed in **Figs. 3D** and **3E**. Importantly, the stress-responsive keratins, *Krt6a* (adjusted p = 1.9 x 10^-175^; log_2_FC = 3.3), *Krt6b* (adjusted p = 7.3 x 10^-37^; log_2_FC = 5.1), *Krt16* (adjusted p = 3.3 x 10^-72^; log_2_FC = 4.9), and *Krt17* (adjusted p = 2.4 x 10^-47^; log_2_FC = 2.1) are among 52 upregulated genes assigned to 4 distinct differentiation-related terms. Upregulation of the stress keratins, together with the chitinase-like (*Chil*), small proline-rich protein (*Sprr*), and serine protease inhibitor (*Serpin*) genes, has been observed in a microarray-based analysis of lesional *Krt16^null/null^* mouse paw skin (26). Such findings are consistent with the aberrant keratinocyte differentiation phenotype previously reported in *Krt16^null/null^* mice (25, 26) and PPK biopsies from individuals with PC (25, 37). There were 191 immune-related DEGs assigned to 45 significant immune terms. In addition to the interleukin genes mentioned above, the chemokines *Cxcl3* (adjusted p = 2.56 x 10^-3^; log_2_FC = 5.4) and *Cxcl2* (adjusted p = 1.92 x 10^-5^; log_2_FC = 4.0) were also upregulated. The alarmins *S100a9* (adjusted p = 8.49 x 10^-35^; log_2_FC = 6.3) and *S100a8* (adjusted p = 2.10 x 10^-35^; log_2_FC = 6.1) were among the most strongly upregulated, consistent with their established role as damage-associated molecular pattern (DAMP) proteins that amplify cutaneous inflammation (41–43).

To identify transcriptional regulators that are potentially associated with the major changes observed in differentiation and immune gene programs, we performed a gene set enrichment analysis (GSEA) against the MSigDB TFT_LEGACY transcription factor target collection (44, 45), using the complete set of expressed genes ranked by log_2_ fold change. This analysis identified AP-2ɑ (AP2ALPHA_01; NES = 1.61, adjusted p = 0.013) (**Fig. 3F**) and NF-κb (NFKAPPAB_01; NES = 1.83, adjusted p = 6.3 x 10 ^-5^) target gene sets (**Fig. 3G**) as being significantly enriched among upregulated genes in lesional paw skin of *Krt16^R123C*/R123C*^* mice.

AP-2ɑ is an established regulator of keratinocyte differentiation (46, 47) and NF-κb functions to promote an inflammatory response in skin (48) while also contributing to epidermal homeostasis (49). These findings identify both transcription factors as upstream regulators poised to account for the differentiation and inflammatory/immune phenotypes occurring in lesional footpad skin of *Krt16^R123C*/R123C*^* mice, with important implications for K16 function in the palmoplantar epidermis (see Discussion).

### Immunostaining for biomarkers confirms that differentiation and innate immunity are disrupted in lesional skin of Krt16^R123C*/R123C*^ mice

To build on the RNA-seq findings, we examined the expression and spatial distribution of relevant biomarkers through immunostaining of mouse paw tissue sections. We found that K16 protein is upregulated in the PPK-like lesions of the *Krt16^R123C*/R123C*^* mice (**Fig. 4A and 4B**). In contrast, K9, a differentiation-associated keratin expressed specifically in glabrous skin, was largely absent from the suprabasal epidermal layers compared with WT controls (**Fig. 4A and 4C**). K14, which is largely restricted to the basal layer in WT epidermis, extended well into the suprabasal layers in lesional skin of mutant mice and exhibited greater staining intensity than in WT skin (**Fig. 4A and 4D**). K10, a marker of keratinocyte differentiation, was modestly elevated in the granular layer and did not significantly deviate in its localization compared to WT controls (**Fig. 4E and 4F**). To assess late differentiation, we stained for filaggrin and found that, like K9, it is significantly reduced in the upper granular layers (**Fig. 4G and 4I**). Together, such alterations in markers of epidermal differentiation support the transcriptomic evidence that keratinocyte differentiation is significantly altered within the PPK-like lesions of *Krt16^R123C*/R123C*^* mice.

**Figure 4.**
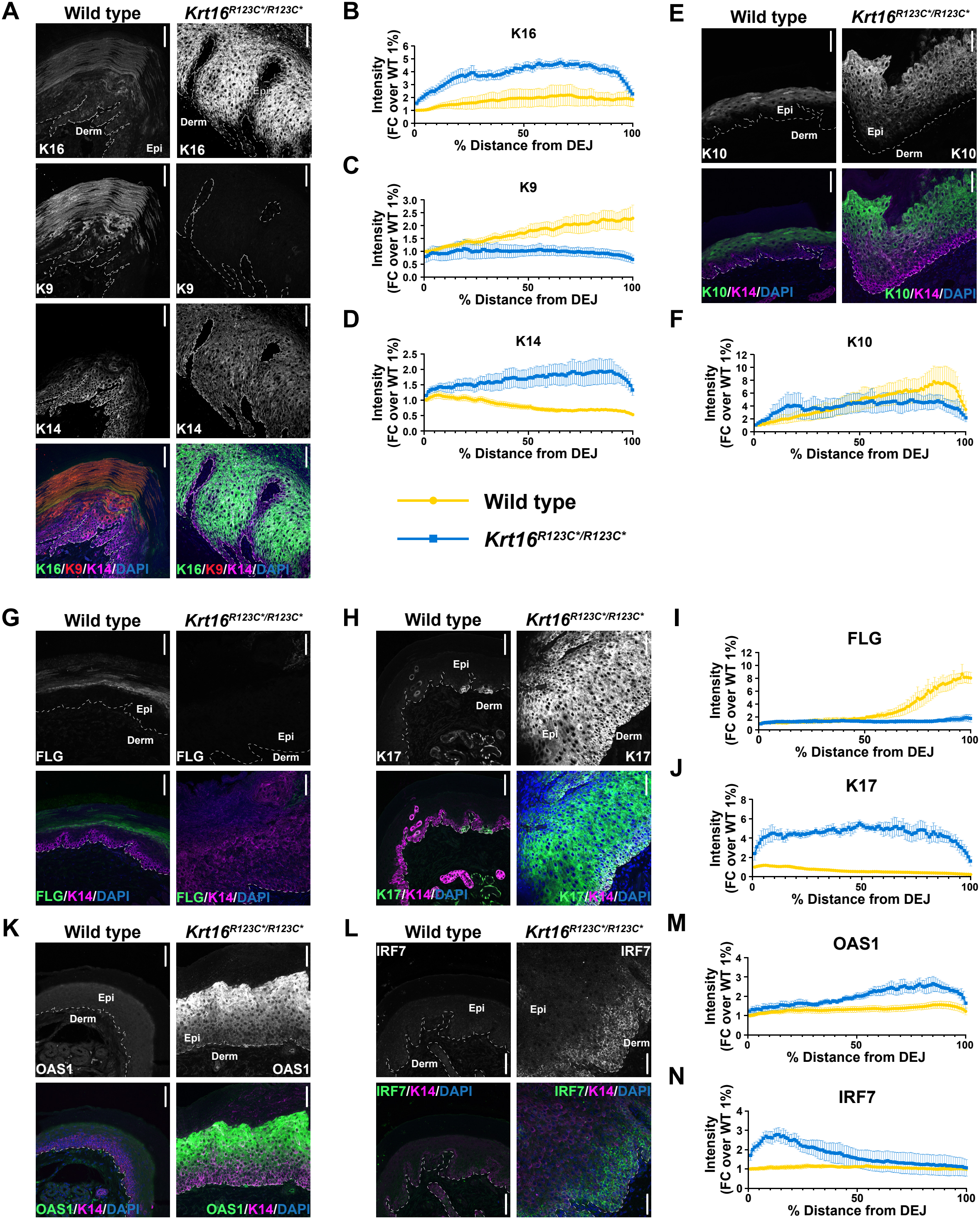
Lesional forepaws in *Krt16^R123C*/R123C*^* mice exhibit aberrant expression of differentiation and inflammatory markers. Single-channel and merged images of multiplexed immunostaining of lesional forepaw skin from wild type (WT) and *Krt16^R123C*/R123C*^* mice at 6 months of age. Each imaging panel shows the indicated target in grayscale (top) with the merged image below, paired with quantification of mean intensity across the epidermis shown as fold change over WT (set to 1%) plotted against percent distance from the dermo-epidermal junction (DEJ), with SE shown in light shading. (A-D) K16 (green), K9 (red), K14 (magenta), and merge (A); quantification of K16 (B), K9 (C), K14 (D). (E, F) K17. (G, H) K10. (I, J) Filaggrin. (K, L, M, N) OAS1 and IRF7. Merged images show K14 (magenta) and nuclei counterstained with DAPI (blue). White dashed line depicts DEJ. n ≥ 3 mice per genotype. Epi = epidermis, Derm = dermis. Scale bars, 50 μm.

As the RNA-seq analysis also indicated altered inflammatory and immune pathways, we next characterized the expression and distribution of inflammatory/immune-related markers in skin tissue. First, we immunostained for K17, known to be elevated in *Krt16^null/null^* mice (24), and found that it is increased by >4-fold throughout the footpad skin epidermis of *Krt16^R123C*/R123C*^* mice (**Fig. 4H and 4J**). Next, immunostaining for OAS1, which is elevated in the footpad skin of *Krt16^null/null^* mice and in the plantar skin of individuals with PC (50), showed an increased signal, with a >3.5 fold change, in the granular layer of *Krt16^R123C*/R123C*^* mice compared to wild type (**Fig. 4K and 4M**). Lastly, immunostaining for IRF7, a master regulator of the type I interferon response (51), showed a nearly threefold increase in signal in the basal and lower spinous layers of the epidermis of *Krt16^R123C*/R123C*^* mice compared with WT mice, which showed low IRF7 signal throughout the epidermis. The increased abundance of K17, OAS1, and IRF7 provides protein-level evidence of an altered inflammatory and innate immunity phenotype in *Krt16^R123C*/R123C*^* footpad skin.

### Expression of K16 R123C alters keratin filament organization in epithelial cells in culture

Next, we sought to compare the respective properties of the R123C mutant protein and the impact of C4R and L109P, the additional off-target mutations in the *Krt16* coding sequence of *Krt16*^R123C*/R123C*^ mice. To do so we transiently transfected CMV-driven expression vectors in human A431 keratinocytes, which express low levels of K16 (data not shown). All transfection assays involving A431 cells entailed the co-expression of iRFP-tagged, but otherwise wildtype, human K6a, to foster a balance between type I and type II keratins. Co-expression of eGFP-mK16WT with hK6a-iRFP consistently gave rise to elaborate, pan-cytoplasmic arrays of eGFP-positive filaments (**Fig. 5A**). A similar filamentous distribution was observed in cells expressing comparable levels of eGFP-mK16 C4R/L109P (the “off-target mutations only” construct; **Fig. 5A**). Cells expressing the WT and off-target only constructs exhibited a low amount of eGFP-positive puncta (12.4±5.4 and 15.5±5.8 puncta per cell (mean±SEM), respectively, in the setting of a rigorous platform for image analysis; see Methods), with no significant difference between the two groups (**Fig. 5B**). By contrast, expression of the original mK16R123C* allele (eGFP-mK16 carrying the C4R, L109P and R123C variants) or the eGFP-mK16R123C variant (which features R123C as a stand-alone change) resulted in a plethora of eGFP-positive puncta concentrated in the peripheral cytoplasm and coarse filament bundles towards the center of transfected cells (**Fig. 5A**). The *Krt16* R123C*mimic construct produced a mean of 44.0±15.3 puncta per GFP-positive cell (**Fig. 5B**), with puncta accounting for 12.7% of the total eGFP signal intensity (**Fig. 5C**), compared with only 3% for the WT K16 construct (**Fig. 5C**). Similar to the *Krt16* R123C*mimic construct, the “R123C-only” construct produced a mean of 52.2±17.1 puncta per eGFP-positive cell, with puncta accounting for 13.4% of the total eGFP signal intensity (**Fig. 5C**). Quantitation of the areal fraction occupied by puncta per cell showed significantly higher values for the R123C-only and PC mouse mimic constructs than for the WT construct (p < 0.001 and p = 0.001, respectively; **Fig. 5D**).

**Figure 5.**
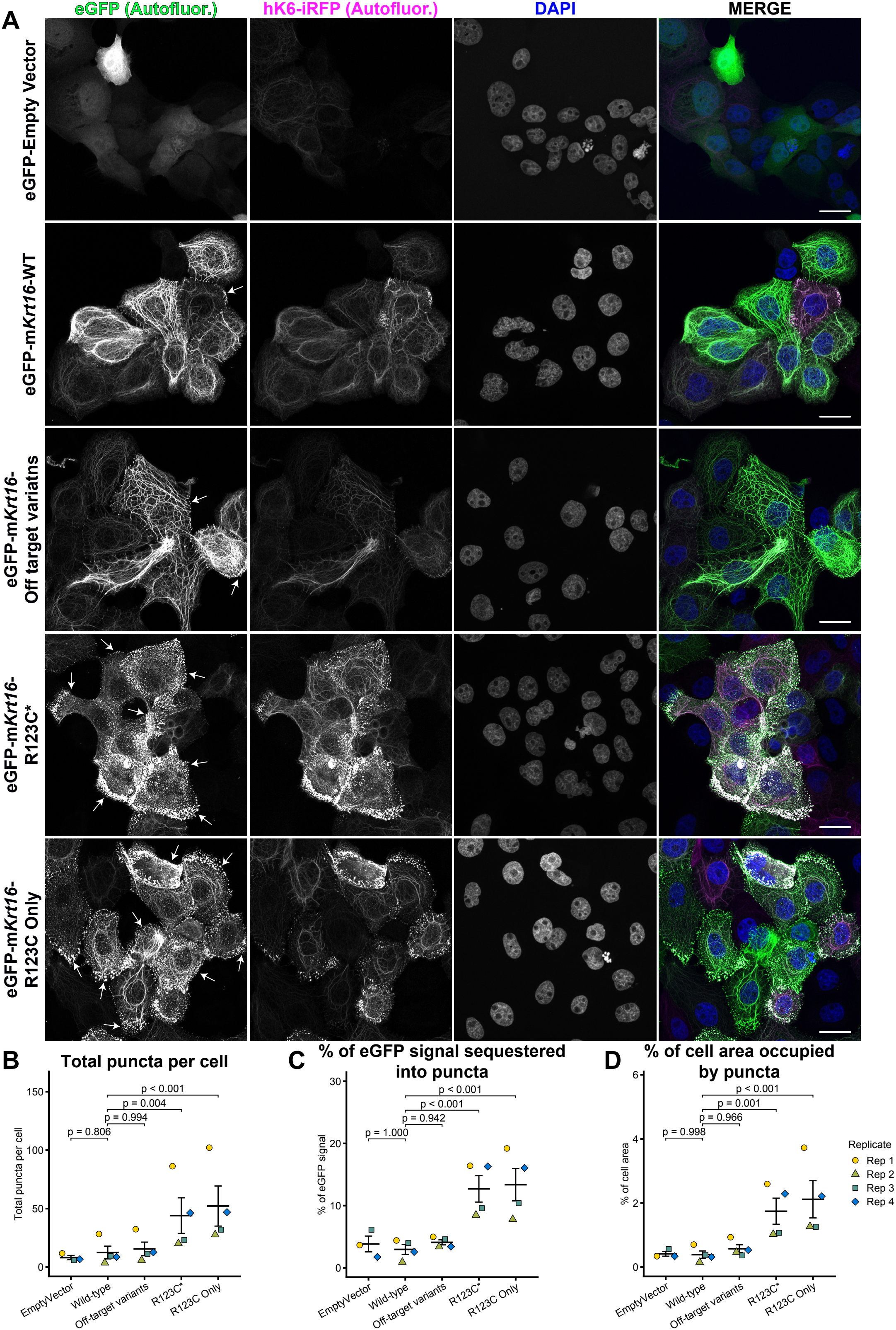
Expression of K16 variants in human A431 keratinocytes. (A) Autofluorescence of A431 cells transfected with h*KRT6*-WT-iRFP and eGFP-Empty Vector, eGFP-m*Krt16*-WT, eGFP-m*Krt16*-Off target variants (C4R/L109P), eGFP-m*Krt16*-R123C* (C4R, L109P, and R123C), or eGFP-m*Krt16*-R123C Only. K6 (magenta) and K16 (green) are visualized through autofluorescence of tag and nuclei are counterstained with DAPI (blue). Scale bar, 25 μm. (B-D) Plots quantifying the number of eGFP positive puncta per cell (B), the percent of eGFP signal that resides within the puncta (C), and the percent of a cell’s area that is occupied by eGFP-positive puncta (D). Data are represented as mean±SEM. Symbols represent the average for each experimental replicate across conditions with a minimum of 3 experimental replicates. Comparisons were made using a linear mixed-effects model, followed by Dunnett’s multiple-comparisons test; adjusted p-values are shown. Scale bars, 25 μm.

### Expression of K16 R123C fails to rescue the stratification and differentiation defects exhibited by KRT16 null NTERT human keratinocytes in culture

When cultured for four days post-confluence, human NTERT keratinocytes undergo stratification to form a flattened, sheet-like “suprabasal” layer that expresses markers of differentiation including K16, K10 and FLG (**Fig. 6A**,**B**; **Suppl. Fig. 6A**), similar to what occurs in human epidermis in situ (50, 52). We previously reported (50) that, unlike parental (control) cells, NTERT keratinocytes homozygous null for *KRT16* fail to stratify when cultured post-confluence (**Fig. 6A**, **Fig. 7A**). To determine whether the K16 status also impacts differentiation in NTERT keratinocytes and assess the impact of the R123C mutation in this setting, we carried out rescue assays in *KRT16* null NTERTs stably by expressing mouse K16 constructs coding for mNeonGreen (mNG) fusion proteins. We first determined that expression of either mK16WT-mNG, mK16R123C-mNG, or empty (mNG) constructs in *KRT16* KO NTERTs (see Methods) did not alter their proliferation, cell cycle progression, and apoptosis (see **Suppl. Fig. 6B-6D**). As expected, expression of mK16-WT-mNG protein rescued the stratification defect exhibited by *KRT16* KO NTERTs (**Fig. 6A**; quantitation in **Fig. 6B**) and partially restored the expression of the differentiation-specific K10 and FLG in the suprabasal layer of post-confluent cultures (**Fig. 7A-7C**). In striking contrast, expression of mK16R123C-mNG completely failed to rescue the stratification defect of *KRT16* KO NTERTs (**Fig. 6A**; quantitation in **Fig. 6B**) which, otherwise, maintained aberrant K10 and FLG expression in the basal layer (**Fig. 7A-7C**). Western blot analyses showed that mNeonGreen levels were significantly lower in the mK16-R123C-mNG-expressing cultures compared to the mK16-WT-mNG ones (**Suppl. Fig. 6E**). These findings, obtained in human NTERT keratinocytes in culture suggest that the mutant K16 R123C protein may be inherently unstable, a prospect that we did not pursue in this study.

**Figure 6.**
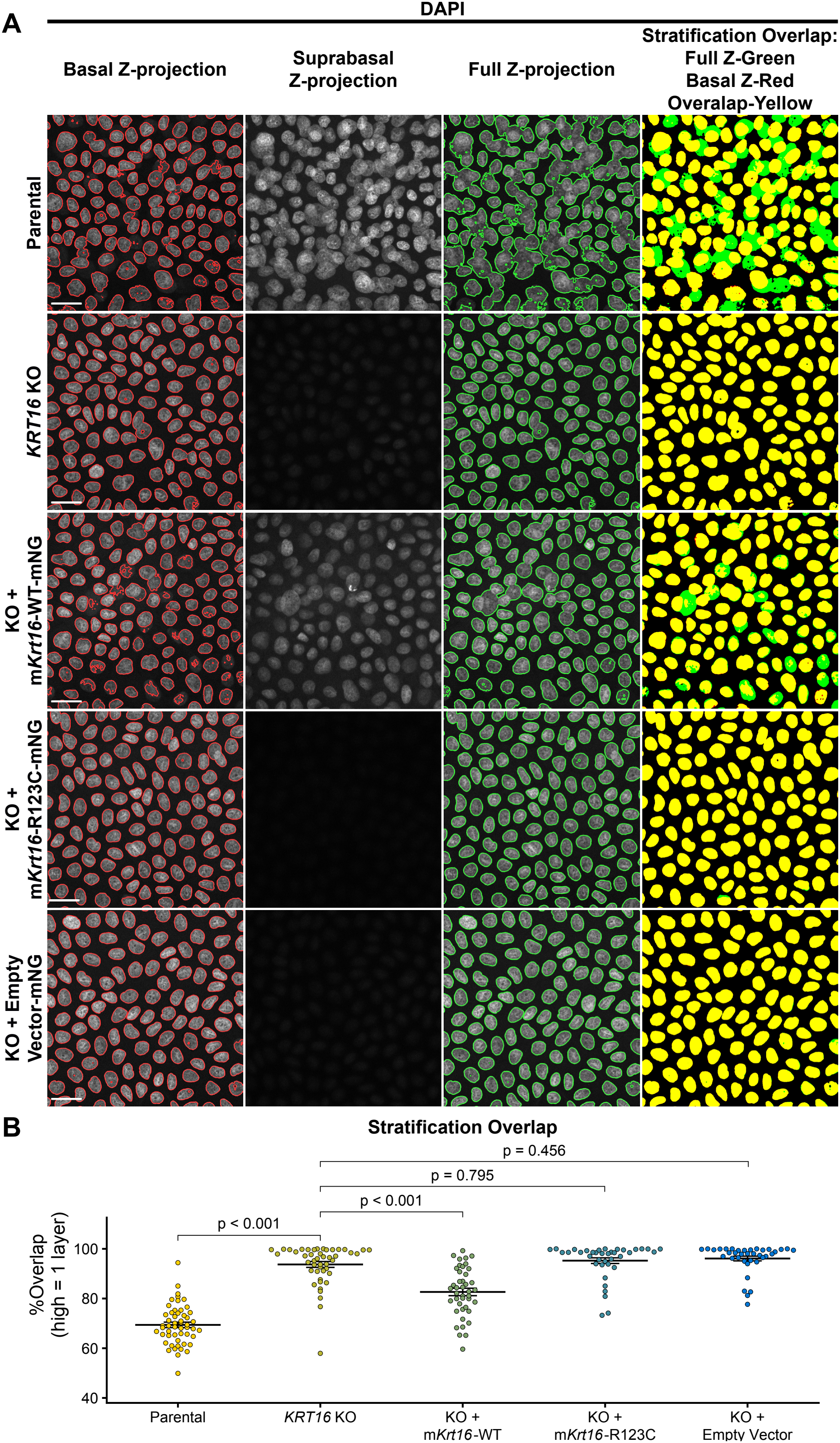
m*Krt16*-R123C construct fails to rescue stratification defect in *KRT16* null human NTERT keratinocytes. (A) Z-projection micrographs of the bottom half basal layer (nuclei outlined in red), top half suprabasal layer, and full Z-projection (nuclei outlined in green) in parental, *KRT16* knockout (KO), KO + *mKrt16*-WT-mNeonGreen (mNG), KO + m*Krt16*-R123C-mNG, and KO + Empty Vector-mNG NTERT keratinocytes. In the full Z-projection, the overlapping cells are colored in yellow and non-overlapping suprabasal cells colored in green. Nuclei counterstained with DAPI. (B) Quantification of the percent of overlap between basal and suprabasal cells. Symbols represent the average of overlap within a single region of interest, with 3 regions of interest from one coverslip, and 2 coverslips across minimum of 3 independent experiments. Data are represented as mean±SEM. Overlap values were compared across conditions by one-way ANOVA followed by Dunnett’s multiple-comparisons test, with KO as control. Scale bars, 25 μm.

**Figure 7.**
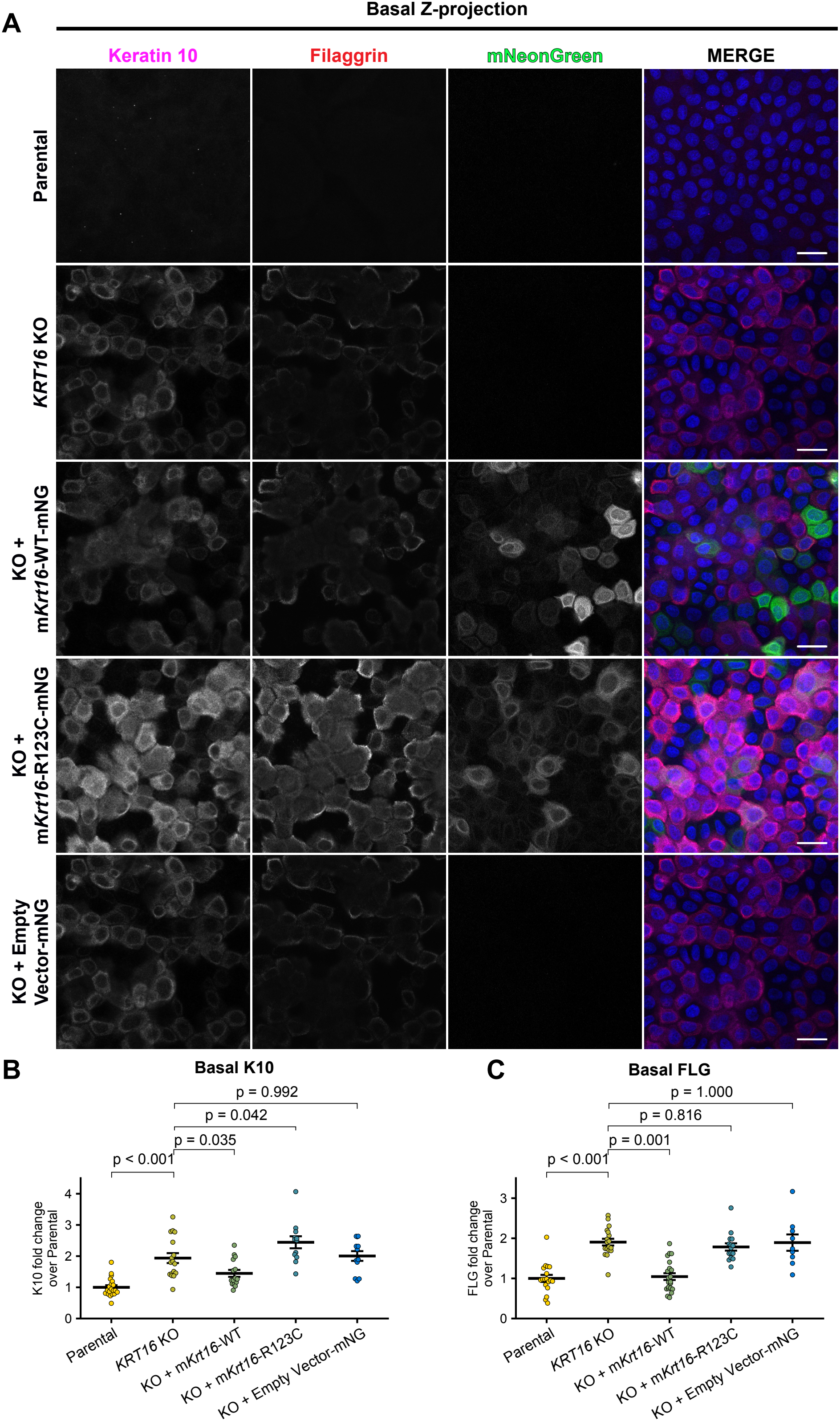
Expression of differentiation markers in parental and in *KRT16* null NTERT keratinocytes re-expressing *mKrt16*-WT or *mKrt16*-R123C. (A) Immunostaining of K10 and Filaggrin (FLG), and autofluorescence of mNeonGreen (mNG) in basal Z-projection micrographs in parental, *KRT16* knockout (KO), KO + m*Krt16*-WT-mNG, KO + m*Krt16*-R123C-mNG, and KO + Empty Vector-mNG NTERT keratinocytes. Nuclei counterstained with DAPI. (B, C) Quantification of fold change of mean intensity over Parental for K10 (B) and FLG (C). Symbols represent the mean intensity within cells averaged across all cells in a region of interest, with 3 regions of interest from a single coverslip, and 2 coverslips across minimum of 2 independent experiments. Data are represented as mean±SEM. Values were compared across conditions by one-way ANOVA followed by Dunnett’s multiple-comparisons test. Scale bars, 25 μm.

## DISCUSSION

Here, we present a novel, genetically and phenotypically relevant mouse model of PC (pEDD-*KRT16*-PC) that provides an unprecedented platform for pre-clinical testing of allele-specific therapies. We show that introduction of the R123C mutation into the mouse *Krt16* gene, corresponding to a human disease-causing pathogenic variant causative for pEDD-*KRT16*-PC, produces a PPK-like phenotype in mice. The forepaw lesions develop by ∼5.5 months of age, are fully penetrant, and do not resolve. They are accompanied by oral epithelial lesions, which also occur in PC (2, 3), and their potential impact on feeding may account for the smaller size of the *Krt16^R123C*/R123C*^* mice as they age past 2 weeks, corresponding to when they transition to solid food. Tissue-level and molecular-level analyses of the footpad skin lesions in *Krt16^R123C*/R123C*^* mice revealed significant alterations in epidermal differentiation and innate immunity, and genesis of an inflammatory response. Such anomalies align particularly well with the hallmark features of PC-associated PPK, as follows. At the tissue level, these include epidermal thickening, substantial hyperkeratosis, and minimal if any sign of keratinocyte fragility. Molecularly, they include strong induction of stress-responsive proteins, K6a/K6b, K16 and K17, and of damage-associated molecular patterns (DAMPS, aka alarmins) (25, 37, 53). Complementary cell culture studies show altered keratin filament organization and protein aggregation in A431 keratinocytes expressing mutant K16 R123C, and a complete failure of the K16 R123C mutant to restore a normal sequence of stratification and differentiation in *KRT16* KO NTERT keratinocytes grown post-confluence.

The *Krt16^R123C*/R123C*^* mice provide a second-generation PC model that offers several advantages over the first-generation *Krt16^null/null^* mouse model (24). These include the actual expression of a frequent PC-causing pathogenic variant in PC, the viability of the *Krt16^R123C*/R123C*^* mice and, perhaps most significantly, their suitability for testing allele-specific therapies. As a model, however, the *Krt16^R123C*/R123C*^* mice deviate from PC in several respects. First, the absence of a phenotype in heterozygous mice represents a key difference with human PC. Lack of a phenotype has also been reported for *Krt16^WT/null^* mice (24) and several other mouse models mimicking keratinopathies (54–59). The reason(s) underlying the apparent normalcy of *Krt16^WT/R123C*^* mice, unlike the case in the human, is not clear but may involve differences in tissue architecture and sensitivity to mechanical stress, and/or reflect species-specific compensatory mechanisms. Second, owing to unanticipated off-target effects, the *Krt16* R123C* allele carries additional in-frame alterations that result in C4R and L109P variants. Poor targeting efficiency and undesired mutational events have been systematically observed in previous efforts aimed at editing the *Krt16* locus in the mouse genome using homologous recombination (24) and the *KRT16* locus in human NTERT keratinocytes using CRISPR-Cas9 (50). Neither the C4R nor the L109P variant has been reported in *KRT16* in the International PC Research Registry, which includes 1,352 genetically confirmed PC individuals (data available at www.pachyonychia.org (1). Separate testing of the impact of C4R and L109P (together) and of the R123C on the assembly properties of mK16 in A431 keratinocytes clearly showed that only the latter is disruptive when expressed in A431 keratinocytes. While we cannot formally rule out that the C4R and/or the L109P variants contribute to the skin phenotype of *Krt16^R123C*/R123C*^* mice, it appears highly likely that the R123C mutation accounts for the bulk of it. Besides, our analysis of exome sequencing data from 272 unique individuals with a genetically-confirmed diagnosis of PC showed that additional hits in other PPK-causing genes are a relatively frequent occurrence (**Suppl. Table 1**). Third, some of the key clinical features frequently observed in PC patients, in particular, nail dystrophy (2, 3), do not occur in *Krt16^R123C*/R123C*^* mice. The latter likely reflects species-related differences in nail tissue architecture along the expression of K42, a K17-like type I keratin most highly expressed in the mouse nail bed (60). Finally, the *Krt16^R123C*/R123C*^* mice have yet to be tested for the sensation of pain at lesional sites on their paws. To that end we observed that, similarly to the *Krt16^null/null^* mice (61), the *Krt16^R123C*/R123C*^* mice show markedly reduced mobility in their housing environment, a known consequence of pain localized to the paws (8). The assessment of pain represents a sophisticated undertaking (8) that will be addressed in future studies.

Analysis of the differentially expressed genes in the PPK-like lesions of *Krt16^R123C*/R123C*^* mice revealed that their dysregulation could be explained, to a significant degree, by the altered activity of two prominent transcription factors: AP2α, which has a significant role in regulating keratinocyte differentiation in the epidermis (46, 47) and NF-kB, which broadly regulates inflammation and the response to stress (62, 63). A primary role for differentiation defects in PC-related PPK is supported by the robust phenotype of *KRT16* null NTERT keratinocytes in culture (50) and its partial rescue by re-expression of (mouse) K16 WT but not K16 R123C. Differentiation defects have also emerged as a contributing factor in a proteomics study of PPK lesions from ten individuals with PC (38), and are consistent with the effectiveness of Erlotinib, an EGF receptor inhibitor, in an off-label study involving ten PC patients (20, 22). Moreover, we recently reported on keratinocyte differentiation defects occurring early on during the genesis of PPK-like lesions in *Krt9^null/null^* mice along with a requirement for K16 expression ahead of *Krt9*/K9 in developing mouse footpad epidermis (64). Collectively, these observations support the contention that impairment of keratinocyte differentiation initiates the development of PPK lesions and then interact with stress and inflammatory signaling to sustain lesion progression.

The involvement of NF-kB in in lesional skin of *Krt16^R123C*/R123C*^* mice was expected given the marked inflammation and the induction of stress-responsive keratin genes, including *Krt6b* and *Krt16*, for which there is experimental evidence of regulation by this master transcription factor (65–67). Dysregulated inflammation and innate immunity represent a major point of convergence between the *Krt16^R123C*/R123C*^* mice (this study), the *Krt16^null/null^* mice (25, 26, 50) and the PPK lesions occurring in PC in patients (25, 37, 50). Our findings strengthen the case for the occurrence of a temporal sequence that accounts for the development of PPK lesions in PC, and likely in other PPKs, as follows. Significant defects in keratinocyte differentiation manifest initially and are subsequently amplified by the genesis of an unabated stress response that includes a massive induction of stress keratin expression. The latter is poised to act as a significant amplifier of PPK pathophysiology (68), as several studies established a key role for them in the regulation of inflammation and innate immunity in skin (25, 50, 68–70). Stated differently, defective epidermal differentiation promotes tissue stress and inflammatory signaling, which in turn reinforces the occurrence of abnormal differentiation.

At a mechanistic level, how the K16 R123C mutation (or any other pathogenic variant) leads to the development of PPK remains undefined and of high interest. A key role for such pathogenic variants altering the response to mechanical cues is highly likely, as the PPK-like lesions preferentially develop at sites of contact with the terrain and, moreover, expression of the *Krt16* gene was recently shown to be sensitive to mechanical cues and regulated by YAP1, a prominent mechanosensitive transcriptional regulator, in the epidermis of mouse footpad skin (64). The significant overlap between the PC-like PPK phenotype exhibited by *Krt16^null/null^* (24) and *Krt16^R123C*/R123C*^* mice, and its lesser severity and later onset observed in the latter (this study), strongly suggest that PC-like PKK represents a loss-of-function phenotype and also that the K16 R123C protein retains a partial amount of K16’s normal function. Besides, the lack of obvious keratinocyte fragility in both models, and in PC itself, is consistent with the finding that K16 is expressed at significantly lower levels relative to other keratins (e.g., K9, K14) in palmoplantar epidermis (38, 71). Altogether, these findings suggest that K16 impacts signaling events significantly more than it contributes to mechanical support, at least in palmoplantar skin (50, 64, 68). The availability of the *Krt16^R123C*/R123C*^* mice and of *KRT16* KO NTERT keratinocytes re-expressing mK16 R123C will provide useful tools to gain much needed mechanistic insight into how pathogenic variants in K16 cause PC.

There is currently no approved treatment that is effective for PC, a direct consequence of the unavailability of suitable *in vivo* models for preclinical testing. The *Krt16^R123C*/R123C*^* mouse strain reported here provides a much-needed model for researchers and clinicians desiring to test the effectiveness of allele-specific and other therapies for this rare genetic disease.

## AUTHOR CONTRIBUTIONS

AO, EC and PAC contributed to the design of the experiments. AO, SG, and EC carried out all experiments, data analysis and their interpretation, with input from PAC. AO, EC and CJ carried out all computational analyses. BS led the effort of producing and vetting of the *Krt16^R123C*/R123C*^* mouse line. IPCRR (JS) contributed the genetic testing data obtained from individuals enrolled in the IPPCR registry. AO and PAC co-wrote the initial draft of the manuscript, which was then reviewed and approved by all authors.

## ACKNOWLEDGMENTS

We are grateful to the members of the Coulombe laboratory for advice and support, to the U-M Transgenic Core Facility for their assistance in producing the *Krt16^R123C*/R123C*^* mouse line and to the PC Project for making relevant data fully accessible to researchers. This work was supported by grant R21 AR083484 from the National Institutes of Health and internal funds at the University of Michigan Medical School.

## METHODS

### Mouse studies

All mouse experiments involving mice were approved by the Institutional Animal Use and Care Committee of University of Michigan Medical School. Mice (C57Bl/6) were maintained in ventilated cages under controlled conditions (30% humidity, 14-h/10-h light-dark cycle, lights on from 06:00 to 20:00, 23°C) and fed chow and water ad libitum.

### CRISPR-Cas9 targeting strategy to generate *Krt16^R123C*/R123C*^* mice

*Krt16^R123C*/R123C*^* knock-in mice were generated by the University of Michigan Transgenic Animal Model Core using CRISPR-Cas9 with two single guide (sg) RNAs and a long single-stranded DNA (ssDNA) donor (34). The wo sgRNAs were designed to cut 44 bp upstream and 125 bp downstream of *Krt16* exon 1, and repair was templated by a ssDNA donor carrying the 531 bp exon 1 with the R123C substitution (CGC→TGC) flanked by 87 bp and 97 bp homology arms; the protospacer adjacent motif (PAM) of each guide was mutated (NGG→NAG) in the donor to prevent re-cutting of the edited allele. Cas9, both guide RNAs, and the donor were microinjected into zygotes from (C57BL/6J x SJ)F1 matings. Of 78 G0 founders, 13 carried the targeted allele by Sanger sequencing of a PCR product amplified from outside both homology arms, confirmed by TA cloning and sequencing. Three founders were backcrossed to C57BL/6J for 6 generations and experimental cohorts were generated by heterozygous crosses. Mice were genotyped by allele-specific amplification refractory mutation system PCR (ARMS-PCR) with a common forward primer and either a wild type or mutant specific reverse primer, and genotypes were confirmed by sequencing at line establishment.

### Whole genome sequencing

Genomic DNA from two homozygous mutant animals and one wild type littermate were sent to Novogene (Sacramento, CA) for sequencing (NovaSeq X Plus Series PE150, 40 Gb per sample). Reads were aligned to GRCm39/mm39 and variants called with GATK HaplotypeCaller. Variants in *Krt16* were reviewed in Integrated Genome Viewer (v2.19.6).

### Human variant data and mouse-human orthology

Individuals with suspected pachyonychia congenita (PC) or another related palmoplantar epidermal differentiation disorder (pEDD) are invited to enroll in the International Pachyonychia Congenita Research Registry (IPCRR), administered by Pachyonychia Congenita Project (PC Project). Participants provide informed consent and complete a questionnaire documenting their symptoms, medical and family history, and photographs of affected areas. The IPCRR is administered under a protocol reviewed and approved by an independent Institutional Review

Board (WCG IRB, Protocol #20040468). Custom 49 (n = 222 patients) or 50 (n = 50) gene panel reports for participants in the IPCRR were provided in deidentified form by Fulgent Genetics. Of the 272 patients, 219 were tested with a 49-gene panel comprising *AAGAB*, *ADAM10*, *AP1S1*, *AQP5*, *CAST*, *CTSC*, *DSC2*, *DSG1*, *DSP*, *EDA*, *ENPP1*, *FZD6*, *GJA1*, *GJB2*, *GJB3*, *GJB4*, *GJB6*, *GRHL2*, *IVL*, *JUP*, *KANK2*, *KLHL24*, *KRT1*, *KRT2*, *KRT5*, *KRT6A*, *KRT6B*, *KRT6C*, *KRT9*, *KRT10*, *KRT14*, *KRT16*, *KRT17*, *KRT83*, *LOR*, *MBTPS2*, *PKP1*, *POMP*, *RHBDF2*, *RSPO1*, *SASH1*, *SERPINB7*, *SLURP1*, *SNAP29*, *TAT*, *TRPV3*, *USB1*, *VPS33B*, and *WNT10A*.

A further 50 patients were tested with a 50-gene version that also included *CRYL1*, and 3 with a 49-gene version that included *GRHL3* in lieu of *GRHL2*. The registry managers selected reports at random (272 unique patients, each with a single report; report dates April 4, 2021 to July 22, 2026). Gene, variant (cDNA and protein), zygosity, and ACMG classification were extracted from each report using the pdfplumber package (v0.11.10) and validated against manual review of n=20 reports. Variants classified as pathogenic or likely pathogenic were categorized as pathogenic in this analysis. Another gene was defined as any gene on the panel other than the one carrying the pathogenic or likely pathogenic variant. Exact (Clopper-Pearson) 95% confidence intervals were calculated in R. Mouse *Krt16* (Uniprot Q9Z2K1) and human *KRT16* (Uniprot P08779) were aligned by BLASTp (72) to identify equivalent residues between species. Variants at the equivalent positions were sought in the registry subset, in ClinVar (NCBI E-utilities), and in gnomAD v4, all queried on November 30, 2026.

### Gross phenotyping and tissue collection

Postnatal growth and development were monitored by weighing individual mouse pups every other day from postnatal day 2 (P2) to post-weaning (P30). Pups were removed from the home cage, placed on a digital balance (Uline 9884), weighed, and immediately returned to the cage. For tissue collection, mice of various ages (from 2 months to 1 year) were euthanized using CO_2_ inhalation, followed by cervical dislocation. Tissues were collected from the following body sites: forepaw, hind paw, tongue, back skin, and tail skin. Back skin was shaved prior to dissection. Following collection, paws and tongue were cut in half medially and divided for molecular and histological analyses. Tissue designated for RNA or protein extraction was processed immediately or snap-frozen in liquid nitrogen and stored at −80°C.

### Histology, immunofluorescence, and image quantification

Tissue was fixed in formalin for 16-18 hours at room temperature, stored in 70% ethanol, and transferred to the University of Michigan Department of Pathology Research Histology Core for paraffin embedding and sectioning. FFPE sections (5 μm) were deparaffinized in Histo-clear (National Diagnostics HS-200) for 20 min, then rehydrated through a graded ethanol series (100% x2, 95%, 70%; 3 min each) and in running water for 5 min. Hematoxylin and eosin Y staining (Abcam ab245880) was performed per the manufacturer’s protocol. For indirect immunofluorescence, sections were blocked in 5% normal goat serum (v/v), 1% BSA (w/v) in PBS for 1 hour, incubated overnight with primary antibody, washed for 5 min x3, and incubated with secondary antibody for 1 hour at room temperature, with both antibodies diluted in blocking buffer. Sections were counterstained with DAPI and mounted in FluorSave (Millipore Sigma #345789) with a #1.5 coverslip. H&E-stained slides were either scanned by the Histology Core at 20x or imaged on a Zeiss fluorescence microscope. Immunofluorescence slides were imaged with a Plan-Apochromat 40× (1.4 NA, oil) objective on a Zeiss LSM 800 confocal microscope (ZEN software). Laser intensity and detector gain were optimized for each fluorophore and kept constant across genotypes. Epidermal and tongue epithelium thickness was measured in QuPath or ImageJ from the bottom of the basal layer to the top of the granular layer, perpendicular to the basal lamina, with genotype blinded. Per-animal means were compared by two-tailed Welch’s t-test in GraphPad Prism. Fluorescence intensity across the epidermis was quantified in Fiji/ImageJ (v1.54) as previously described (50). Sum z-projections were generated for each image, and at least two non-overlapping straight line ROIs (200 pixels wide) were drawn per section from the dermal-epidermal junction (DEJ) to the stratum corneum, covering the living layers of the epidermis. Intensity along each line was recorded per channel (ImageJ Line Profile) as the average of 200 parallel 1-pixel lines. To account for differences in epidermal thickness, line distance was normalized to total length (0-100%), and intensity values were averaged into 100 bins of 1% each. ROIs were averaged per section, and sections (at least two per animal) were averaged to give a single profile per animal (n = 1). Within each experiment and channel, all profiles were expressed as fold change over the mean wild-type (WT) intensity in the first bin (0-1% from DEJ). They were then pooled across experiments and presented as mean ± SEM per bin (at least 3 animals per genotype).

### Quantitative real-time PCR (qRT-PCR) analysis

RNA from tissues was isolated and purified using the Qiagen RNeasy Lipid Tissue Kit (Qiagen 74804) according to the manufacturer’s protocol. RNA from cultured cells was isolated and purified using the Qiagen RNeasy Mini Kit (Qiagen 74104). For qRT-PCR, purified RNA was treated and reverse transcribed using the Bio-Rad iScript gDNA Clear cDNA Synthesis Kit (Bio-Rad 1725034) according to the manufacturer’s protocol, as described (50, 64). Subsequently, qRT-PCR was performed using the complementary DNA (cDNA) template, iTaq Universal SYBR Green Supermix (Bio-Rad 1725122), and gene-specific primers on a CFX 96 Real-time System (Bio-Rad) under the following conditions: 95°C for 5 min, followed by 40 cycles of 95°C for 10 s and 60°C for 30 s. A “no template” control and melt curve were included in every PCR run. The normalized expression value of the target gene was determined by first averaging the relative expression of the target gene for each cDNA sample (ΔCq = average *Cq*_target_ gene − average *Cq*_reference_ gene) and then normalizing the relative expression value of the experimental condition to the control condition (2-(*ΔCq*_Experimental_ − *ΔCq*_Control_)).

### Bulk RNA sequencing

RNA from tissues was isolated and purified using the Qiagen RNeasy Lipid Tissue Kit (Qiagen 74804) according to the manufacturer’s protocol. RNA from cultured cells was isolated and purified using the Qiagen RNeasy Mini Kit (Qiagen 74104). For bulk RNA sequencing, RNA (from tissue or cells) was treated with Qiagen RNase-free DNase Set (Qiagen 79254) using the manufacturer’s protocol and transferred to Plasmidsaurus (San Francisco, CA) for library prep and sequencing. Samples were run on a Novaseq X Plus platform, with read length of approximately 90 base pairs. A quality check of the reads was performed using FastQC v0.12.1 and filtered with fastp v0.24.0 (poly-X trimming, 3’ quality trimming, minimum Phred 15, minimum length 50 bp). Reads were aligned with STAR v2.7.11 to GENCODE vM38 (GRCm39), UMI-deduplicated with UMIcollapse v1.1.0, and quantified with featureCounts v2.1.1. For differential expression analysis, fractional counts were rounded to integers and analyzed with DESeq2 v1.52.0. We used default median-of-ratios normalization, Wald tests, Benjamini-Hochberg adjustment, and DESeq2’s independent filtering. Cutoffs for differentially expressed genes (DEGs) were defined as adjusted p < 0.05 and |log2 fold change| > 1. Ensembl IDs were mapped to symbols with org.Mm.eg.db. For the overrepresentation analyses, conditional hypergeometric tests (GOstats v2.78.0) were run and conditioned so that parent terms were not tested with genes of a significant child term. Gene set enrichment analysis (GSEA) was performed using fgsea (v1.38.0) on annotated genes ranked by DESeq2 log2 fold change for *Krt16^R123C*/R123C*^* versus wild type. The mouse transcription-factor target gene sets were acquired from MSigDB C3 TFT_LEGACY collection using msigdbr (v26.1.0), and significance was defined as Benjamini-Hochberg-adjusted P<0.05.

### Protein extraction and western blot analysis

Proteins were extracted from tissues and cells using 6.5 M urea buffer (50 mM Tris-HCl, pH 7.5; 150 mM NaCl; 5 mM EDTA; 1% Triton X-100; and 6.5 M urea) and supplemented with Pierce Phosphatase Inhibitor Mini (Thermo Scientific A32957) and Roche cOmplete protease EDTA-free inhibitor (Millipore Sigma 11873580001) tablets for western blot analysis.

Supernatants were collected after centrifugation (16,000 x g, 20 min, 4°C) and total protein concentration was determined using the Pierce BCA Protein Assay Kit (Thermo Scientific 23227) according to the manufacturer’s instructions. Proteins were denatured by boiling at 95°C for 5 min with Laemmli buffer (Bio-Rad 1610747) supplemented with dithiothreitol (DTT) to a final concentration of 50 mM. SDS-PAGE was performed using 4% to 15% gradient gels (Bio-Rad 4561084) or 4% to 20% gradient gels (GenScript M00656). Gel-bound proteins were transferred to polyvinylidene difluoride (PVDF) membranes (Bio-Rad 1620177) using a Trans-Blot Turbo Transfer system (Bio-Rad 1704150EDU). Blots were blocked in 5% BSA (w/v) in phosphate-buffered saline (PBS) containing 0.1% Tween20 for 1 hour at room temperature and incubated overnight at 4°C with primary antibodies diluted in blocking buffer. Secondary antibodies were diluted in blocking buffer and applied for 1 hour at room temperature.

SuperSignal West Pico PLUS Chemiluminescent Substrate (Thermo Fisher 34580) or ECL Select Western Blotting Detection Reagent (Cytiva RPN2235) and imaged using a FluorChem Q System (ProteinSimple). The numbers below each lane in Fig. 2B indicate the mean fold change in K16 or K14 band intensity normalized to HSP90 and expressed relative to WT, averaged across two independent technical replicate immunoblots.

### Plasmid constructs

Mammalian plasmids were generated by Twist Biosciences (San Francisco, CA). Various *Krt16* complementary DNAs (cDNAs) were synthesized into a pTwist-CMV vector containing a CMV enhancer and promoter for expression in mammalian cells. Plasmid sequences were verified via whole plasmid sequencing (Plasmidsaurus).

### A431 cells, transient transfection, and immunofluorescence

A431 cells were obtained from the American Type Culture Collection (ATCC; Manassas, VA). Cells were cultured in Dulbecco’s Modified Eagle Medium (DMEM; Gibco 11996065) supplemented with 10% FBS (v/v) and 1% penicillin and streptomycin (Gibco 15140122). A431 cells were electroporated using the Lonza 4D-nucleofector X Unit with the SF Cell Line 4D-Nucleofector X Kit (Lonza V4XC-2032) and program EQ-100. A total of 0.5 ug of plasmid was used to transfect 0.4 million cells. A431 cells were plated onto coverslips for immunofluorescence assays and allowed to grow for 24 hours. Media was removed and cells were fixed in 4% paraformaldehyde for 15 min, washed in PBS for 5 min x3, counterstained for DAPI and mounted onto slides for imaging. Images were captured using a Zeiss LSM800 confocal microscope.

### Quantification of keratin aggregates in A431 cells

Z-stacks were converted to maximum-intensity projections and analyzed in Fiji using a custom macro. Nuclei were segmented from the DAPI channel using a Gaussian blur (σ = 2 pixels), Otsu thresholding, and watershed separation. Objects with an area of 50–800 µm² and a circularity ≥ 0.2 were retained. Each nucleus was assigned a non-overlapping cell territory using Voronoi tessellation, with territories limited to 20 µm from the nucleus, except in one experiment in which a 60-µm limit was used. The eGFP channel was background-subtracted using a median filter with a radius of 35 pixels and thresholded at five times the Triangle auto-threshold value. The same thresholding procedure was applied to all images and conditions, and touching objects were separated using watershed. Within each cell territory, small puncta (0.1–4 µm²; circularity ≥ 0.7) and large puncta (≥ 4 µm²; circularity ≥ 0.2) were identified and counted.

Filament fragments were excluded from the small-puncta analysis. Object counts, areas, and integrated fluorescence intensities were summed for each cell. Outlines of the segmented nuclei, cell territories, and counted objects were overlaid on the eGFP images for manual validation and documentation. Untransfected cells were excluded using an experiment-specific cutoff for whole-cell eGFP integrated fluorescence intensity. Only cells containing at least one punctum were included in the analysis. The total number of puncta per cell, percentage of cell area occupied, and percentage of eGFP signal sequestered in aggregates were averaged for each condition within each experiment. These experiment-level means were plotted together in **Figure 5**. Four independent experiments were performed. Differences relative to wild type were assessed in R (v4.6.0) using a linear mixed-effects model with experiment included as a random effect, followed by Dunnett’s multiple-comparisons test. Statistical significance is indicated in the figure panel.

### Stable transfection of human NTERT keratinocytes and post-confluent cultures

NTERT cells were transfected as previously described (50). Briefly, cells were electroporated using the Lonza 4D-nucleofector X Unit with the P3 Primary Cell 4D-Nucleofector X Kit (Lonza V4XP-3032) and program DS-138. Following transfection cells were grown in G418 media (250 μg/mL) for two weeks and then subjected to FACS sorting using BD FACS Discover S8 to sort individual cells into single colonies based on high mNeonGreen expression. Clones were grown for additional two weeks and imaged for robust and uniform keratin-mNeonGreen staining.

### Quantification of stratification and differentiation in NTERT keratinocyte cultures

Confocal z-stacks were imported into Fiji/ImageJ (73) using Bio-Formats. For each image, the basal layer was defined from the DAPI channel as all z-slices from the bottom of the stack through the first slice reaching 98% of the maximum mean DAPI intensity. Basal layers were called with a custom ImageJ macro and curated manually. To estimate stratification (Fig. 6), maximum-intensity DAPI projections were made of the basal layer and of the full stack. Nuclei were segmented in each projection by minimum cross-entropy (Li) thresholding. Percent overlap was the area of the intersection of the basal and total nuclear masks divided by the total nuclear mask area, so lower overlap indicates a greater contribution of suprabasal nuclei. Differentiation markers were quantified on sum-intensity projections of the basal layer in CellProfiler 4.2.8 (74), using a pipeline adapted from (50) with nuclei identified by minimum cross-entropy thresholding (smoothing scale 3, threshold correction factor 1). Per-cell fluorescence intensity was expressed as fold change over the parental mean within each experiment, and normalized data from all experiments were pooled (Fig. 7B). Each condition was analyzed in at least three independent experiments, with two coverslips per condition and three images per coverslip. Data are mean ± SEM. Conditions were compared with KO by one-way ANOVA with Dunnett’s multiple-comparisons test on per-image values (n = images), using R (v4.6.0).

### Flow cytometry analyses

Cells were cultured as previously described (50) and harvested at 75% confluence (mNeonGreen expression) or 4 days post-confluence (cell death and cell cycle). Cells were detached with 0.25% trypsin (Gibco), neutralized with equal volume of DMEM containing 10% FBS, and of complete KSFM in a 1:1:2 ratio. Cells were pelleted by centrifugation (190 × g, 5 min), resuspended in ice-cold sterile PBS, and analyzed within 10 min. FACS experiments were then processed and analyzed by the University of Michigan Flow Cytometry core with the following settings. mNeonGreen expression was assessed on a BD FACSDiscover S8 Cell Sorter (BD Biosciences) using BD FACSChorus software (v6.2.0), with DAPI (1 µg/mL) used as a viability dye. Debris was excluded on light loss versus side scatter (SSC). Doublets were excluded first by forward scatter (FSC-H versus FSC-W) and then by SSC (SSC-H versus SSC-W). Live cells were identified as DAPI-negative events. mNeonGreen-Gates (SSC versus 488 fluorescence) were set using untransfected parental (WT) and *KRT16* KO cells, and mNeonGreen positive cells were then gated across conditions. Acquisition was stopped after 10,000 singlet events, and the percentage of mNeonGreen-positive live cells is reported. Cell death and cell cycle were assessed on a ZE5 Cell Analyzer (Bio-Rad). For cell death assay, cells were stained with the LIVE/DEAD Fixable Red Dead Cell Stain Kit for 488 nm excitation (Invitrogen, L23102) according to the manufacturer’s instructions. Cells were gated on FSC-A versus SSC-A, and dead cells were identified as events with high LIVE/DEAD signal (577/15 nm band-pass). For cell cycle analysis, cells were fixed in 4% paraformaldehyde for 15 min and stained with FxCycle Violet Ready Flow Reagent (Invitrogen, R37166) adhering to manufacturer instructions. Singlets were selected on FxCycle Violet pulse height versus width. DNA content (FxCycle Violet-A, 405) was fitted with the Watson (pragmatic) cell-cycle model in FlowJo (v10.6.2) to estimate G1, S, and G2/M fractions, with 10,000 events recorded per sample.

Data are represented as mean±SD. Each dot represents an individual measurement in an individual mouse with minimum n = 40 measurements per biological replicate. Two-tailed Welch’s t-test. (E) H&E-stained dorsal tongue sections showing thickened epithelium of *Krt16^R123C*/R123C*^* mice. Inset highlights disrupted filiform papillae (fp) architecture and hyperkeratosis in the mutant. (F) Quantification of tongue epithelium thickness. (D) Quantification of epidermal thickness. Data are represented as mean±SD. Each dot represents an individual measurement in an individual mouse with minimum 50 measurements per biological replicate; n = ≥ 3 mice per genotype. Two-tailed Welch’s t-test. Dashed black line depict basal lamina.

## Supplementary Materials

**Supplemental Figure 1.**
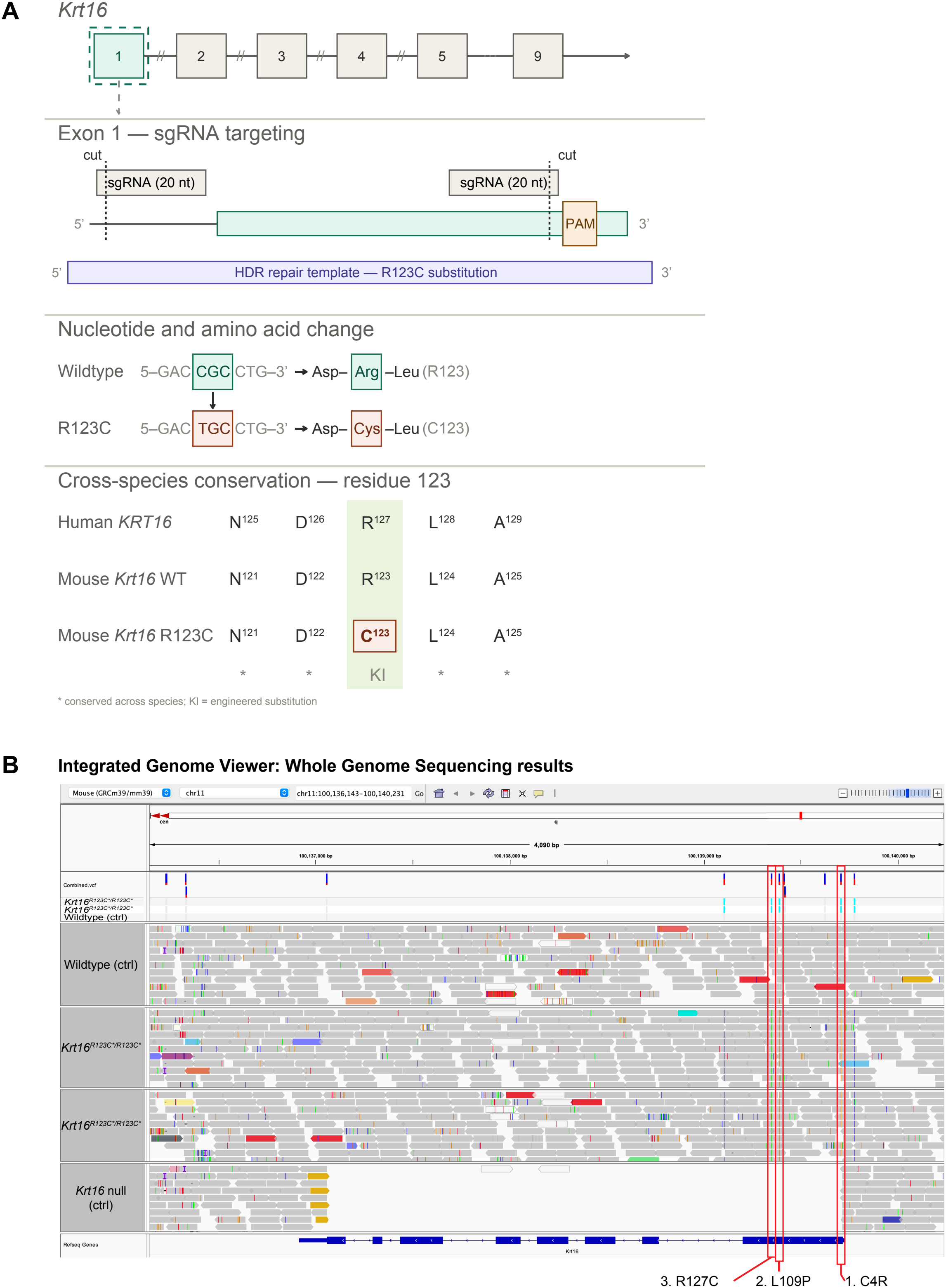
CRISPR-Cas9 guide RNA strategy for R123C knock-in and visualization of whole genome sequencing results. (A) Schematic of the *Krt16* gene with locations of the guide RNAs used for CRISPR within the exon 1 of *Krt16*. The nucleotide changes introduced in *Krt16* to create the arginine (CGC) to cysteine (TGC) 123 allele are shown along with a comparison of amino acid homology between human *KRT16* WT, mouse *Krt16* WT, and mouse *Krt16* R123C. (B) Snapshot of Integrated Genome Viewer of whole genome sequencing from one wildtype, two *Krt16^R123C*/R123C*^*, and one *Krt16^null/null^* mice. Substitutions in *Krt16^R123C*/R123C*^* mice are highlighted across genotypes with a red box and labeled C4R, L109P, and R123C.

**Supplemental Figure 2.**
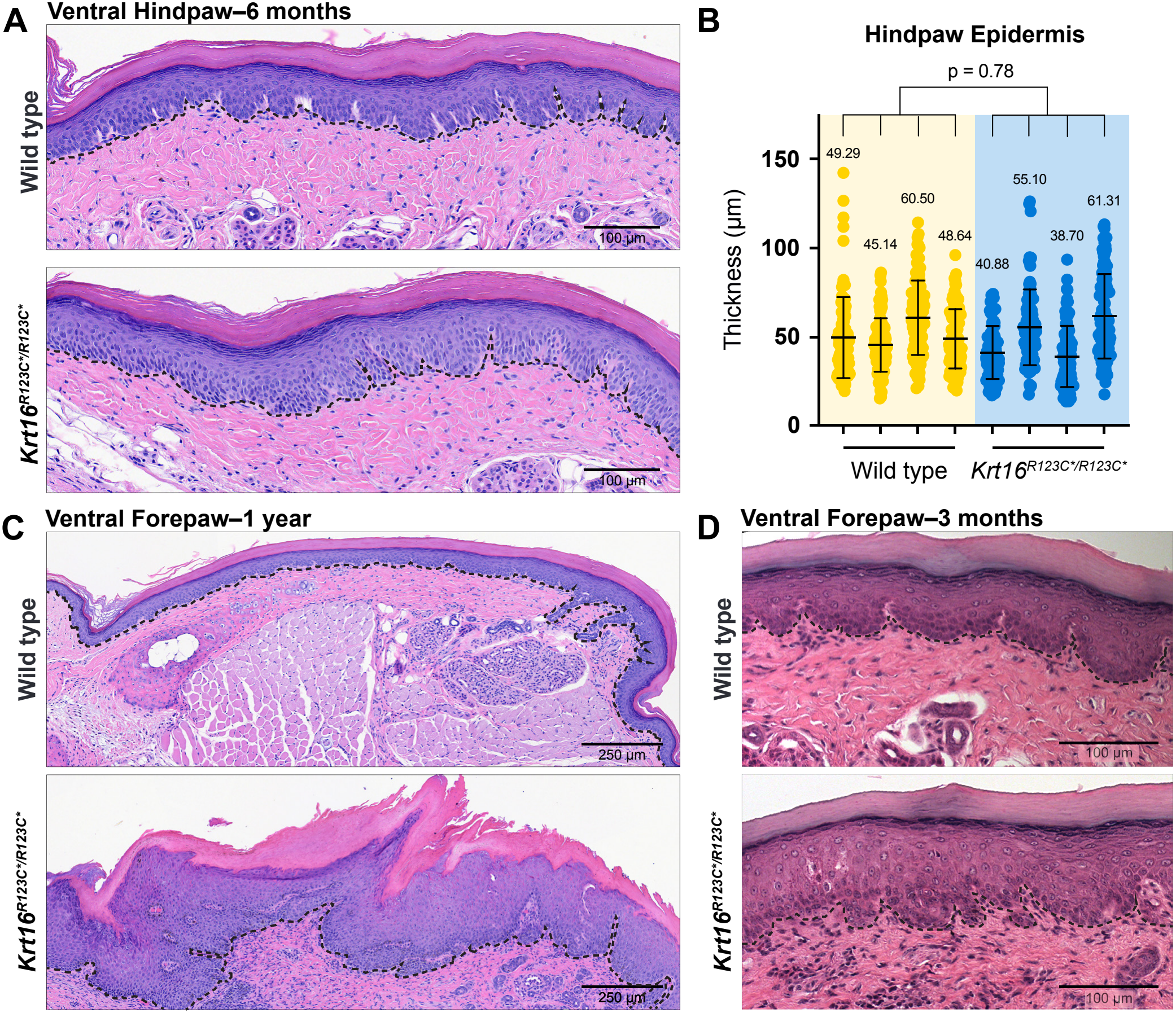
P**P**Ks **in *Krt16^R123C*/R123C*^* mice emerge in an age- and tissue-specific manner and persist with aging.** (A, B) Representative H&E-stained sections (A) and quantification (B) of epidermal thickness in hind paw glabrous skin of wild type and *Krt16^R123C*/R123C*^* mice at 6 months of age. Symbols in (B) represent individual measurements. Average of epidermal thickness across all measurements for a single animal were compared by two-tailed Welch’s t-test. Data are represented as mean±SD. Scale bars, 100 μm. (C,D) Representative H&E-stained sections of ventral forepaw of wild type and *Krt16^R123C*/R123C*^* mice at 1 year (C) and 3 months (D) of age. Scale bars, 250 and 100 μm, respectively.

**Supplemental Figure 3.**
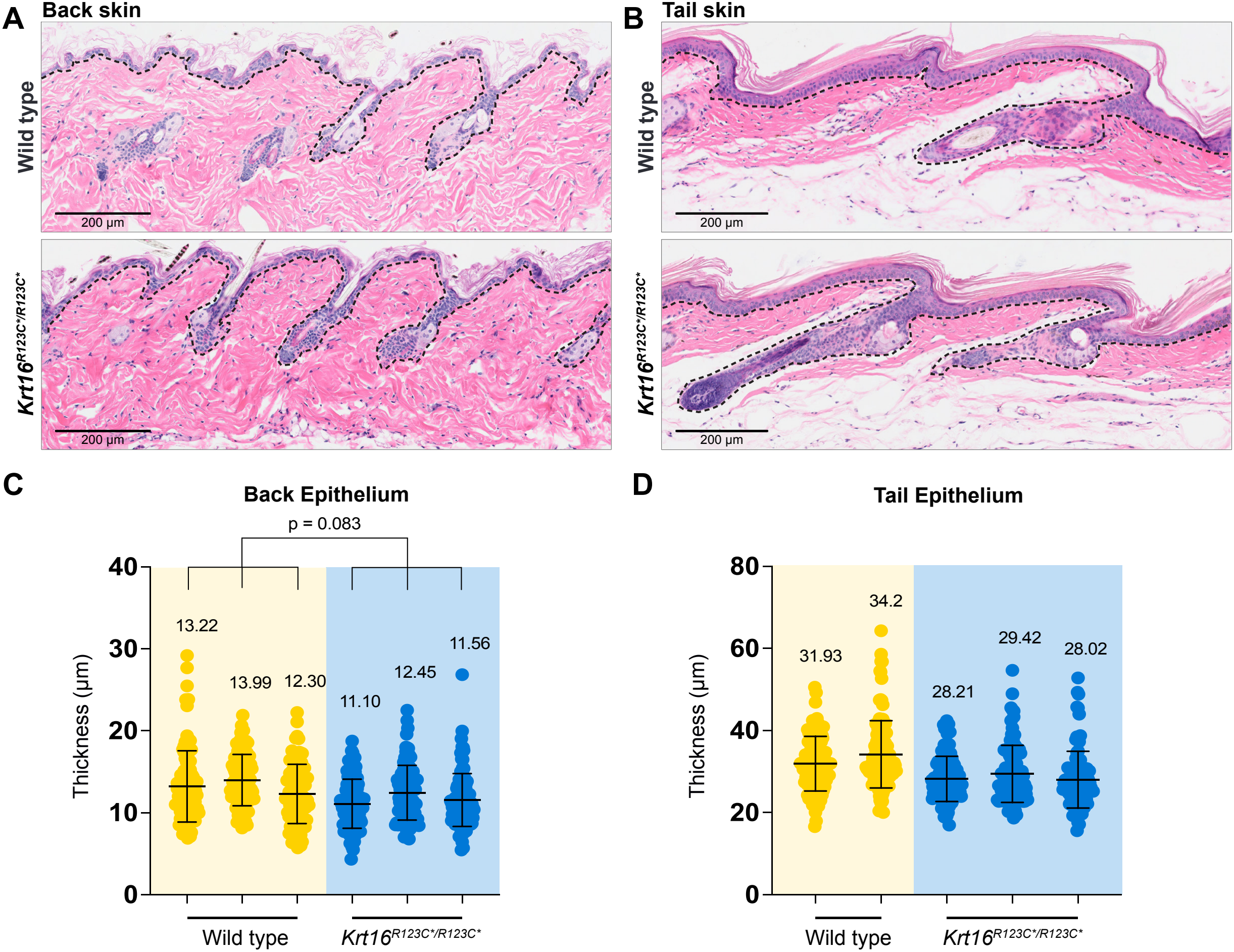
The R123C allele does not induce histological anomalies in back or tail skin at baseline. (A, C) Representative H&E-stained sections (A) and quantification of epidermal thickness (C) in back skin of wild type and *Krt16^R123C*/R123C*^* mice at 6 months of age. (B, D) Representative H&E-stained sections (B) and quantification of epidermal thickness (D) in tail skin of wild type and *Krt16^R123C*/R123C*^* mice at 6 months of age. Black dashed line depicts epidermal-dermal junction. Scale bars, 200 μm. In (C) and (D) each data point represents a single measurement in a mouse. Data are represented as mean±SD. Statistical significance in (C) was determined by two-tailed Welch’s t-test.

**Supplemental Figure 4.**
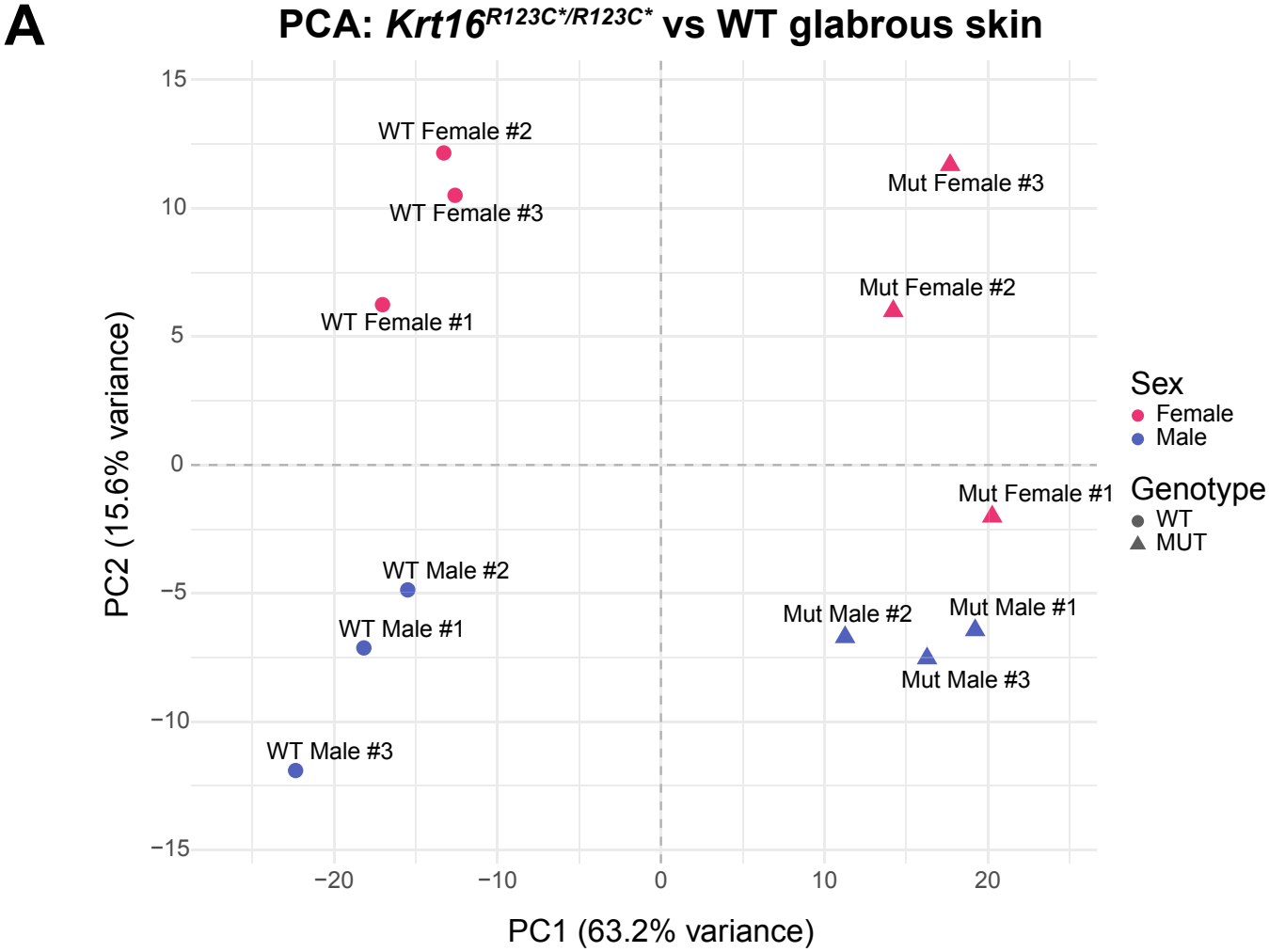
Principal component analysis of RNA sequencing data of footpad skin in 6 months old *Krt16^R123C*/R123C*^* and wild type mice. (A) PCA of *Krt16^R123C*/R123C*^* (triangles) and wildtype (circles) mice. Females are colored in pink and males in blue.

**Supplemental Figure 5.**
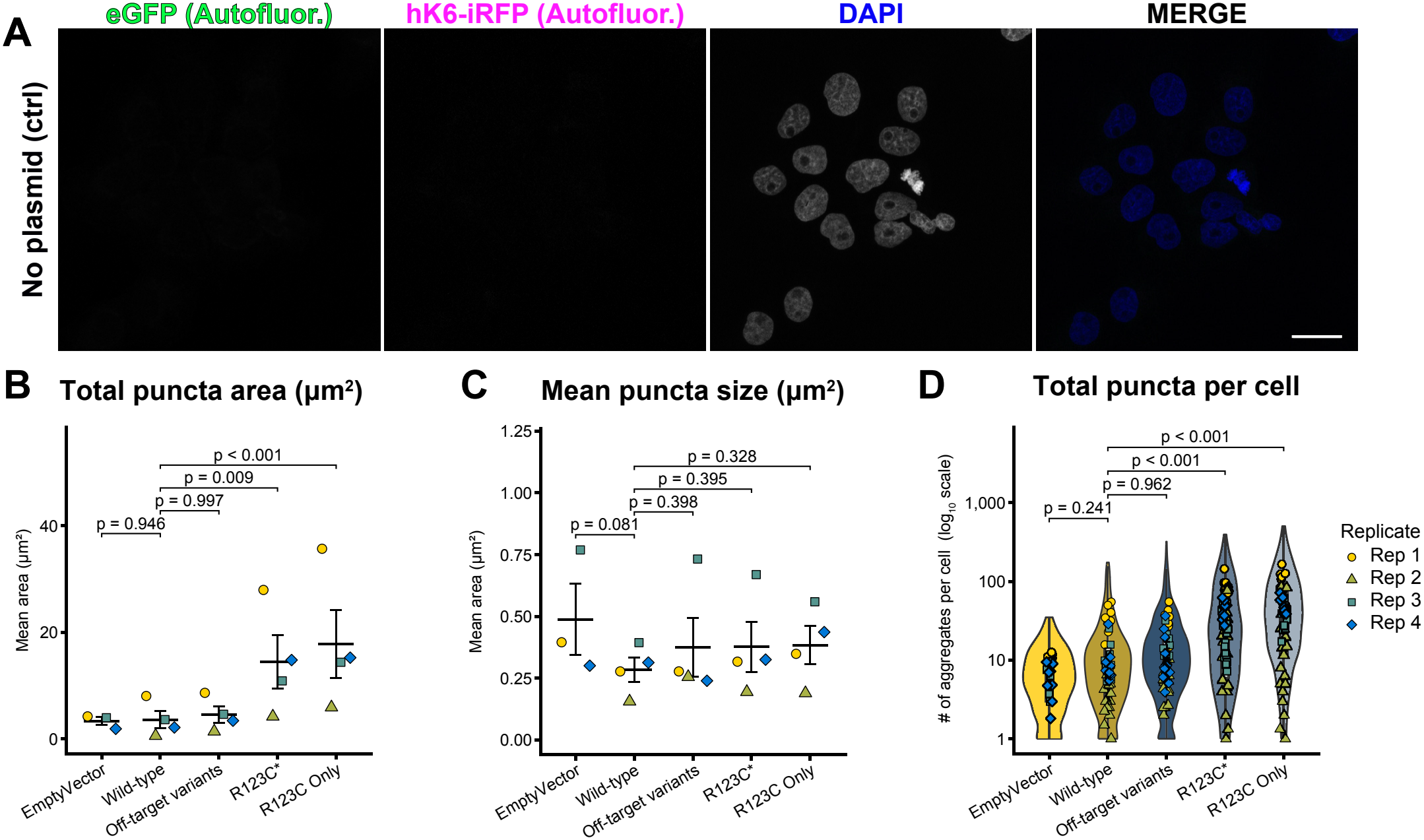
T**r**ansient **transfection assays in A431 keratinocytes.** (A) Representative micrographs of untransfected A431 cells, shown as controls. Nuclei counterstained with DAPI (blue). Scale bar, 25 μm. (B-D) Quantification of total puncta area throughout a cell (B), mean puncta size (C), and median puncta per cell pooled across replicates (D). Symbols represent the average for each experimental replicate across conditions with a minimum of 3 experimental replicates. Data are represented as mean±SEM. Comparisons were made using a linear mixed-effects model, followed by Dunnett’s multiple-comparisons test; adjusted p-values are shown.

**Supplemental Figure 6.**
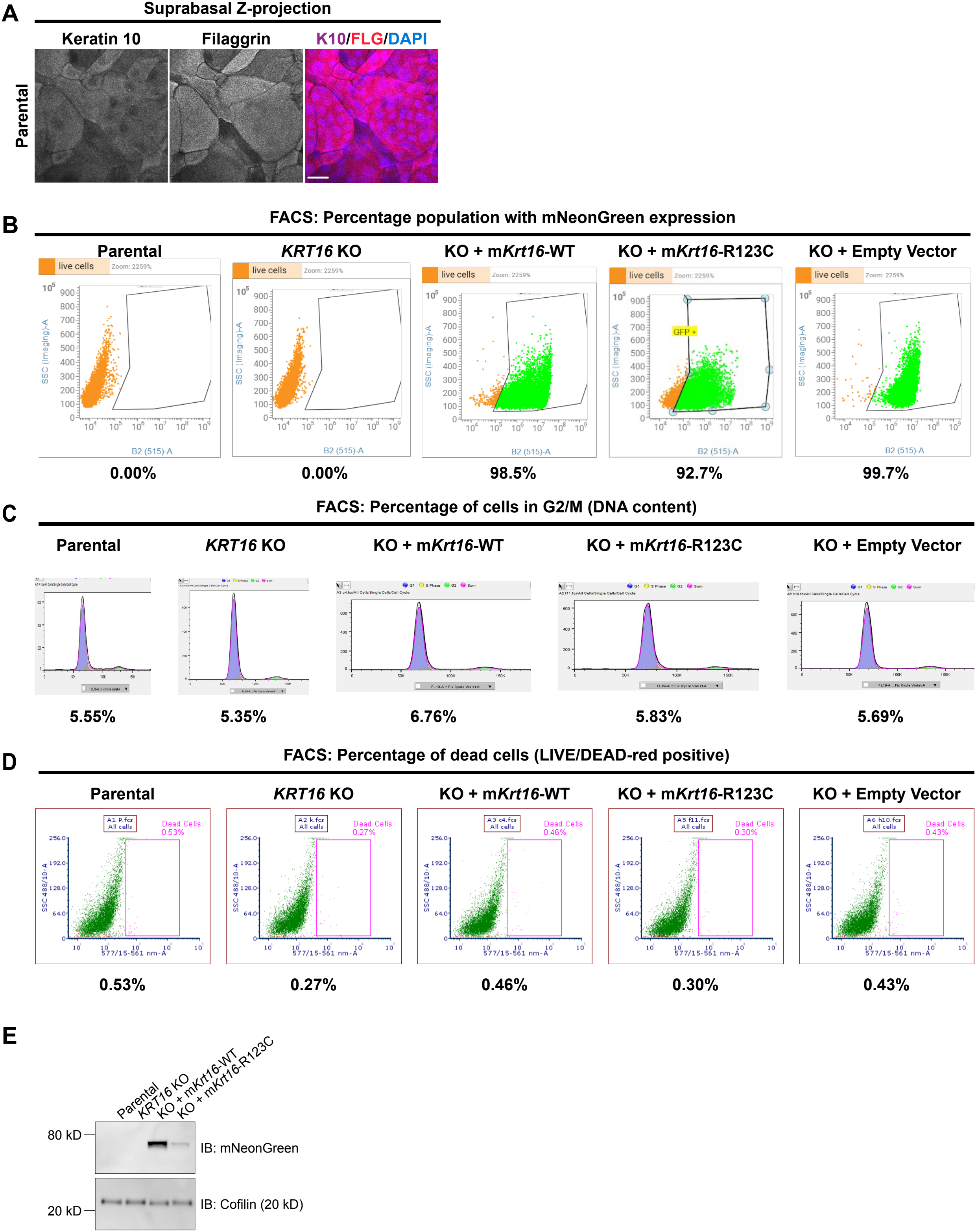
Validation of stable m*Krt16*-mNG-expressing NTERT lines. (A) Representative micrograph depicting K10 and filaggrin expression in the suprabasal layer of parental NTERT cells at 4d post-confluence. Scale bars, 25 μm. (B-D) Fluorescence-activated cell sorting of parental, *KRT16* knockout (KO), KO + m*Krt16*-WT-mNeonGreen (mNG), KO + m*Krt16*-R123C-mNG, and KO + Empty Vector-mNG NTERT keratinocytes, reporting on mNG expression across the population of cells (B), the percentage of cells in G2/M phase (C), and percentage of dead cells (D). (E) Western blot of parental, *KRT16* KO, KO + m*Krt16*-WT-mNeonGreen (mNG), and KO + m*Krt16*-R123C-mNG whole cell lysates immunoblotted for mNeonGreen and cofilin (loading control).

**Supplemental Table 1.**
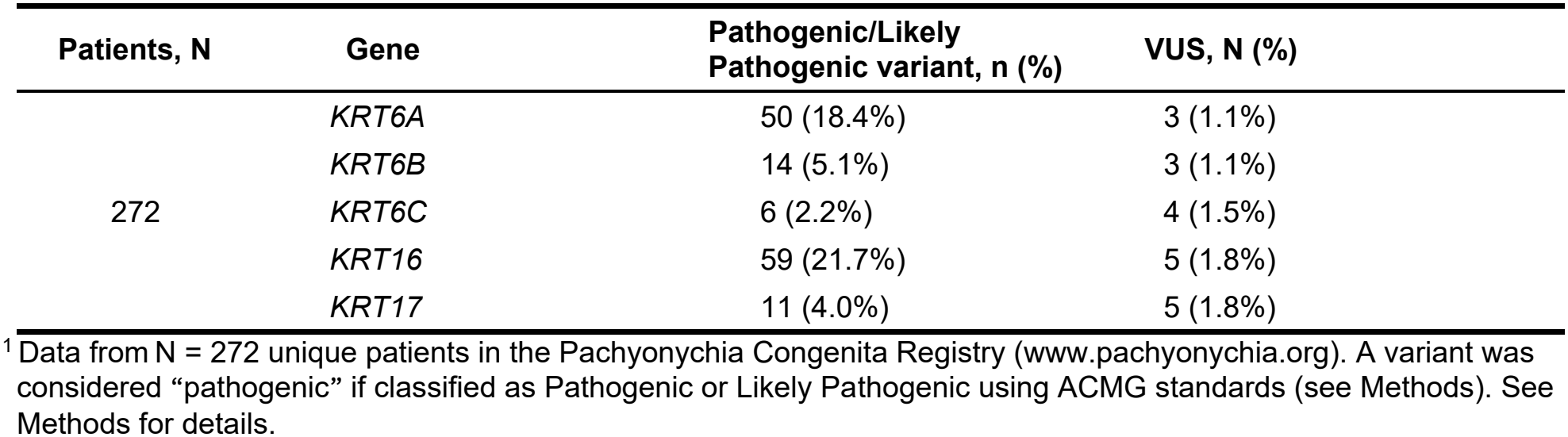
Prevalence of pathogenic/likely pathogenic variants and variants of uncertain significance (VUS), by gene, in the Pachyonychia Registry^1^

**Supplemental Table 2.** Co-occurrence of a second variant among patients with a pathogenic/likely pathogenic variant in a given keratin gene: a distinct VUS in the same gene, or a variant of any classification in a different gene.

| **Patients, N** | **Gene** | **Patients with P/LP variant, N** | **Add’tl VUS in the same gene<sup>1</sup>, N (%)** | **Addt’l variant in a different gene<sup>2</sup>, n (%)** |
|---|---|---|---|---|
| 272 | *KRT6A* | 50 | 0 (0.0%) | 20 (40.0%) |
|  | *KRT6B* | 14 | 0 (0.0%) | 5 (35.7%) |
|  | *KRT6C* | 6 | 0 (0.0%) | 1 (16.7%) |
|  | *KRT16* | 59 | 0 (0.0%) | 31 (52.5%) |
|  | *KRT17* | 11 | 0 (0.0%) | 4 (36.4%) |

<sup>1</sup> An “Addt’l VUS” is a different variant, currently classified as VUS, in the same gene.
<sup>2</sup> An “Addt’l variant in a different gene” is a variant of any classification (pathogenic, likely pathogenic, VUS or other) in any of the 50 genes tested in the gene panel (other than the one in that row).

**Supplemental Table 3.** Patients with a pathogenic/likely pathogenic variant in a PC gene (*KRT6A*, *KRT6B*, *KRT6C*, *KRT16*, *KRT17*) that also carry a variant in another gene.

| **<sup>1</sup> Part 1 - Number of variants in any other genes tested in the panel, listed by keratin gene:** |  |  |  |  |  |  |
|  | ***KRT6A*** | ***KRT6B*** | ***KRT6C*** | ***KRT16*** | ***KRT17*** | **Any of the five** |
|---|---|---|---|---|---|---|
| P/LP variant in another gene | 3 | 3 | 0 | 4 | 0 | 10 |
| VUS only in another gene | 17 | 2 | 1 | 27 | 4 | 51 |
| No variant in another gene | 30 | 9 | 5 | 28 | 7 | 79 |
| **Total patients (N)** | **50** | **14** | **6** | **59** | **11** | **140** |
| *% with a variant in another gene* | *40.0%* | *35.7%* | *16.7%* | *52.5%* | *36.4%* | *43.6%* |
| **<sup>2</sup> Part 2 - Identification of the individual genes:** |  |  |  |  |  |  |
|  | ***KRT6A*** | ***KRT6B*** | ***KRT6C*** | ***KRT16*** | ***KRT17*** | **Any of the five** |
| *DSP* | 4 | — | — | 3 | 1 | 8 |
| *GJB2* | 2 (1 P/LP) | 2 (2 P/LP) | — | 4 (3 P/LP) | — | 8 (6 P/LP) |
| *WNT10A* | 3 (2 P/LP) | 1 (1 P/LP) | — | 2 (1 P/LP) | — | 6 (4 P/LP) |
| *KANK2* | 1 | — | — | 4 | — | 5 |
| *KRT9* | 1 | — | — | 4 | — | 5 |
| **<sup>2</sup> Part 2 - Identification of the individual genes:** |  |  |  |  |  |  |
|  | ***KRT6A*** | ***KRT6B*** | ***KRT6C*** | ***KRT16*** | ***KRT17*** | **Any of the five** |
| *DSG1* | — | — | — | 3 | 1 | 4 |
| *FZD6* | 1 | 2 | — | 1 | — | 4 |
| *KRT10* | 2 | — | — | 2 | — | 4 |
| *KRT17* | 1 | — | — | 2 | n/a | 3 |
| *LOR* | 1 | — | — | 2 | — | 3 |
| *PKP1* | — | 1 | — | 2 | — | 3 |
| *CAST* | 1 | — | — | 1 | — | 2 |
| *GJB3* | 2 | — | — | — | — | 2 |
| *GJB4* | 1 | — | — | 1 | — | 2 |
| *IVL* | 1 | — | — | 1 | — | 2 |
| *JUP* | 1 | — | — | 1 | — | 2 |
| *SASH1* | — | 1 | 1 | — | — | 2 |
| *SERPINB7* | — | — | — | 2 | — | 2 |
| *SNAP29* | 1 | — | — | 1 | — | 2 |
| *TRPV3* | — | — | — | 1 | 1 | 2 |
| *VPS33B* | — | — | — | 1 | 1 | 2 |
| *ENPP1* | — | — | — | 1 | — | 1 |
| *GJA1* | 1 | — | — | — | — | 1 |
| *KRT2* | — | — | — | 1 | — | 1 |
| *KRT5* | 1 | — | — | — | — | 1 |
| *KRT6B* | 1 | n/a | — | — | — | 1 |
| *KRT83* | — | — | — | 1 | — | 1 |
| *MBTPS2* | — | — | — | 1 | — | 1 |
| *RHBDF2* | 1 | — | — | — | — | 1 |
| *RSPO1* | — | — | — | 1 | — | 1 |
| *USB1* | — | — | — | 1 | — | 1 |

<sup>1</sup> Top section relates the number of patients with a pathogenic/likely pathogenic (P/LP) variant in the keratin gene identified at the top of each column, sorted into three groups that do not overlap: presence of at least one P/LP variant in another gene; presence of a VUS but no P/LP variant in another gene (“VUS only”); and no variant in another gene on the text panel. The three groups add up to the total (N) in each column.
<sup>2</sup> Bottom section is a completement to the top section and relates the identity of the other genes included in the testing panel (see Methods) in which patients with known pathogenic variants in a “PC gene” carry one or more additional variants. Each cell is the number of patients with a variant of any classification for the gene in that row; “(n P/LP)” means n of those patients had a P/LP variant in that gene and the rest had a VUS only; “—” means none; “n/a” marks a gene’s own column.

**Dataset S1 (separate file). Pathway and gene Ontology (GO) enrichment analysis of upregulated differentially expressed genes from RNA-seq.**

Complete list of significantly enriched terms across Krt16^R123C*/R123C*^ versus WT glabrous skin tissue. Upregulated genes (n=452; DESeq2, adjusted p < 0.05 and log2 fold change > 1) were tested against all 15,300 genes tested for differential expression using the conditional hypergeometric test in GOstats v2.78.0 (GO release 2026-01-23). The 36 terms with Bonferrroni-adjusted p < 0.05 are listed and column definitions are in the README tab.

